# RNA Polymerase II and Bacterial RNA Polymerase Respond Differently to RNA Duplex Formation Within the RNA Exit Channel

**DOI:** 10.64898/2026.12.10.772886

**Authors:** Junqiao Zhu, Michael Z. Palo, Connor I. White, Aaron A. Hoskins, Robert Landick

## Abstract

Nascent RNA can fold into duplex structures within the RNA exit channel of bacterial RNA polymerase (RNAP) and such structures alter transcription dynamics by modulating pausing and termination. Whether the exit channel itself affects duplex folding, and whether duplexes act on RNAPII and other RNAPs in the same way, remains unclear. Here, we report that RNA duplexes also can form within the eukaryotic RNAPII exit channel; how the channel affects their formation; how an exit channel duplex affects pausing; and how these mechanisms differ between bacterial and eukaryotic RNAPs. Using antisense RNA oligonucleotides to form defined duplexes in *Escherichia coli* (*Eco*) RNAP and *Saccharomyces cerevisiae* (*Sce*) RNAPII, we show that both *Eco* and *Sce* RNAPs stabilize the duplexes against strand dissociation. Both RNAPs permit RNA–RNA but not RNA–DNA duplexes to form. *Eco*RNAP also tolerates duplex mismatches whereas *Sce*RNAPII does not. Exit channel–duplex formation has opposite effects on pause duration: some duplexes can enhance *Eco*RNAP pausing but duplexes always reduce pausing by *Sce*RNAPII by inhibiting backtracking. Combined our results suggest different regulatory adaptations to co-transcriptional RNA folding between bacterial and eukaryotic RNAPs.

**SIGNIFICANCE STATEMENT:** Nascent RNA can regulate the polymerase producing it and *vice versa*. In bacteria, RNA duplexes inside RNA polymerase’s RNA exit channel prolong transcriptional pausing. Whether this is also true in eukaryotes is unknown. We show that yeast RNA polymerase II also accommodates and stabilizes such duplexes, but they reduce pausing by hindering backtracking. Unlike the bacterial enzyme, yeast RNA polymerase poorly tolerates mismatches and neither enzyme can stably form DNA–RNA duplexes within the RNA exit channel. Thus, nascent RNA duplexes have opposite regulatory effects in bacteria and eukaryotes, and this may have implications for how transcriptional regulation and nascent RNA folding co-evolved in these organisms.

## INTRODUCTION

Transcription by RNA polymerase (RNAP) and the structure of the nascent RNA are coupled in both directions, a relationship described as a “two-way street” (1, 2). RNA structures that form within or upstream of the RNA exit channel interact with RNAP and alter transcription, and RNAP in turn shapes how the RNA folds within the channel (**Fig. 1A**). How RNAP might guide RNA folding inside the exit channel is not well understood. Duplex formation in the channel is subject to at least two influences. First, the limited space within the channel could sterically impede folding. In an elongation complex (EC) that is actively transcribing, the channel is too narrow to hold an RNA duplex, and it must widen to accommodate a hairpin in a paused complex (3, 4). Thus, exit-channel dynamics determine if space is available for RNA duplex formation. Second, protein–RNA interactions within the channel could stabilize the folded RNA and thereby promote duplex formation—or potentially do the opposite.

**Figure 1.**
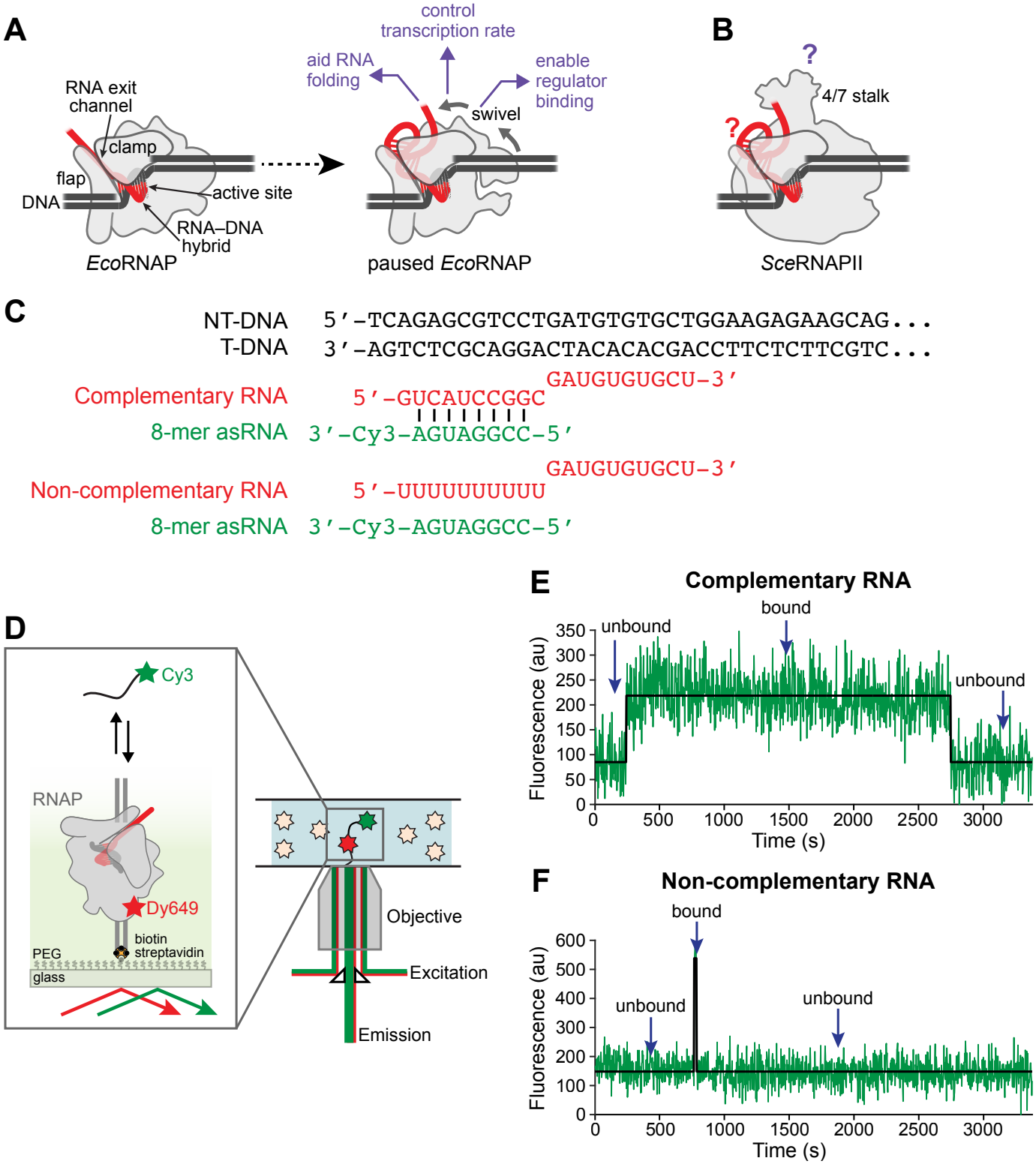
CoSMoS Assay for asRNA Binding to Immobilized RNAP Complexes. (**A**) Nascent RNA duplex formation with the *Eco*RNAP exit channel can impact various transcriptional and co-transcriptional activities. (**B**) It is unclear if RNA duplexes can form within the exit channel of *Sce*RNAPII. (**C**) Nucleic-acid scaffold design for the CoSMoS assay based on the *his* pause sequence. An 8-mer asRNA oligo labeled with a 3′-Cy3 dye can pair with the complementary nascent RNA starting 2 nt upstream from the RNA–DNA hybrid. The non-complementary scaffold is used as a control. (**D**) Experimental schematic of the two-color CoSMoS assay for monitoring RNAP–asRNA interactions. (**E**, **F**) Representative fluorescence trajectories showing asRNA binding events to *Sce*RNAPII on the complementary (E) and non-complementary RNA scaffolds (F).

Structures of paused and terminating bacterial RNAP complexes show how an RNA duplex can be accommodated within the exit channel. In the *his* paused complex, positively charged residues of the flap, dock, and clamp domains contact the phosphate backbone of the hairpin (**Fig. 1A**). A positively charged path that follows the 5’ stem of the pause hairpin also leads the 5’ end of the RNA chain out of the channel across the β’ dock and β helices, suggesting that paths of positive charge help duplexes form in the channel (3). A similar path exists in RNAPII connecting the exit channel with the known path of upstream RNA along RPB4,7 (5). The bacterial RNAP facilitates formation of exit-channel RNA duplexes (6), but whether the RNAPII exit channel hinders or assists duplex formation is still unresolved (3, 7). Some of the residues that contact the pause hairpin in bacterial RNAP are conserved across all multi-subunit RNAPs (3). In principle, the RNAPII channel could stabilize a nascent duplex in a similar way. However, it is not known whether an RNA duplex can form within the RNAPII exit channel (**Fig. 1B**). Eukaryotic polymerases also contain numerous other accessory factors that could influence nascent RNA folding. For example, the KOW domains of the elongation factor DSIF (Spt4/5) further enclose the RNAPII exit path and form an RNA clamp that holds the transcript near the exit tunnel (8). These factors add potentially more opportunities to restrict or guide RNA folding during transcription.

Correspondingly, a duplex in or adjacent to the exit channel can potentially stabilize or inhibit transcriptional pausing. RNA structures that form at the upstream edge of RNAP, or RNA anchored to the RNAP surface, can prevent the RNA from re-entering the exit channel during backtracking and favor forward translocation (9). For example, at the HIV-1 pause, human RNAPII pauses mainly because a weak RNA–DNA hybrid allows it to backtrack, and formation of the upstream TAR structure counteracts backtracking and promotes escape (10). In bacterial RNAP, hairpin-stabilized pauses can occur by formation of the pause hairpin in the exit channel and by stabilizing the swiveled conformation of RNAP, which allosterically inhibits trigger-loop folding (3). For RNAPII, much less is known about how nascent RNA structure in the exit channel acts on the elongation complex and if it can allosterically stabilize the paused state(s) or inhibit the pause by preventing backtracking.

Since much of RNA processing (capping, splicing, 3′-end cleavage) happens co-transcriptionally in eukaryotes, nascent RNA structure and pausing of RNAPII can potentially impact the composition of the transcription product itself (11). Among RNA processing factors, regulation of transcriptional activity by the U1 small nuclear ribonucleoprotein (snRNP) in regulating RNAPII activity is particularly compelling given that the polymerase and snRNP can associate with one another (12-15). U1 snRNP recognizes 5′ splice sites (SS) by base pairing between the SS and the very 5′ end of the snRNA to form an RNA duplex. Although colocalization of U1 with transcribing RNAPII likely facilitates co-transcriptional 5′SS recognition, it is intriguing to speculate that more intimate interactions between the transcriptional and splicing machinery may occur as well. Probing of nascent RNAs within the channel by the 5′ end of the U1 snRNA and subsequent duplex formation could facilitate SS recognition in a privileged environment (away from other RNA binding proteins) and provide a molecular means for coupling SS recognition to transcriptional regulation.

To address these questions, we compared the kinetics of RNA-duplex formation in the exit channels of a bacterial (*Escherichia coli*; *Eco*) RNAP and eukaryotic (*Sce*; yeast) RNAPII. We assembled purified RNAPs on RNA–DNA scaffolds and then mimicked intramolecular duplex formation by addition of antisense RNA oligonucleotides (asRNA) to the nascent RNA (6). We then measured the kinetics of asRNA binding and unbinding using Colocalization Single-Molecule Spectroscopy (CoSMoS) (16). These single-molecule assays were complemented with bulk transcription assays to identify how the asRNAs influenced RNAPII activity. Our results show that asRNAs, but not asDNAs, readily bind to both *Eco*RNAP and *Sce*RNAPII, that the polymerases stabilize the duplexes against strand dissociation, and that *Eco*RNAP, but not the yeast enzyme, can stably accommodate duplexes with mismatches. This suggests that mismatch-containing 5′SS (such as those found in yeast) are unlikely to be recognized while the SS is within the exit channel. During transcription, asRNAs reduced pausing by *Sce*RNAPII by inhibiting backtracking—opposite of the effect on pausing seen with *Eco*RNAP. Combined our results indicate that both bacterial and eukaryotic RNAP exit channels can accommodate RNA duplexes but with opposed outcomes for potential transcriptional regulation by nascent RNA structure.

## RESULTS

### Observation of RNA duplex formation in the RNAP exit channel by CoSMoS

To observe asRNA binding to RNAP transcriptional complexes directly, we developed a single-molecule, fluorescence-based assay using CoSMoS in which the lifetimes of asRNA–RNAP complexes could be monitored as freely diffusing, fluorescent asRNAs colocalized with immobilized, fluorescent transcription complexes on a slide surface. We generated C-terminally SNAP-tagged *Eco*RNAP (β’ subunit) and *Sce*RNAPII (Rpb1 subunit), since these fusions have previously been used in CoSMoS assays of transcription (17, 18). The polymerases were purified, conjugated with SNAP-Surface 649, and the excess dye was removed using a size exclusion column. To test whether the labeled RNAPs remained active, we reconstituted ECs by assembling the purified, labeled RNAPs on a 90-bp oligonucleotide scaffold and measured their activity by extension of the RNA after NTP addition. The labeled *Sce*RNAPII^Dy649^ showed transcription activity similar to that of unlabeled *Sce*RNAPII, and *Sce*RNAPII^Dy649^ showed transcription activity similar to that of *Eco*RNAP^Dy649^ (**Sup. Fig. S1**). These results confirm that the labeled RNAPs can assemble into ECs on RNA–DNA scaffolds and remain transcriptionally active, consistent with prior studies (17, 18).

We next reconstituted ECs by assembling the labeled RNAPs on a 50-bp oligonucleotide scaffold based on the *his* pause sequence (6) containing a 5′-biotinylated template strand (**Fig. 1C**) and immobilized them on a streptavidin-coated, passivated glass surface for CoSMoS imaging. We then introduced an asRNA oligo (1 nM) complementary to the segment of the nascent RNA within the exit channel (*i.e*., the 8 nucleotides (nt) of nascent RNA starting 2 nt upstream from the RNA–DNA hybrid) and labeled with a 3′-Cy3 dye. We then observed colocalization of the asRNA Cy3 signal with the Dy649-labeled ECs using two-color CoSMoS with alternating 532-nm and 633-nm excitation on a multi-wavelength micro-mirror total internal reflection fluorescence (mmTIRF) microscope (16, 19, 20) (**Fig. 1D**). For both the *Eco* and *Sce* ECs, we observed asRNA spots that colocalized with the polymerases for many minutes (**Fig. 1E**). To determine if these events represented sequence-dependent interactions with the nascent RNAs within the exit channels or non-specific binding events, we carried out a control experiment in which the nascent RNA in the EC was changed to a poly-U tract with limited complementarity to the asRNA (**Fig. 1F**). The asRNA showed minimal binding and colocalization with these ECs for either RNAP: binding events were detected at 3% of *Eco*ECs and 3% of *Sce*ECs containing the U-tract RNA, compared with 23% and 25%, respectively, for ECs containing the complementary RNA. In addition, the few asRNA colocalization events at the non-complementary ECs were transient and often lasted only a single frame (**Fig. 1F**). Together, these data indicate that the majority of detected binding events observed between ECs and complementary asRNAs represent sequence-specific interactions. Thus, colocalization of asRNAs with the immobilized RNAPs can report on duplex formation within the exit channel.

### The exit channels of *Eco*RNAP and *Sce*RNAPII stabilize RNA duplexes

To examine how duplex stability varies with asRNA length, we analyzed the distributions of observed asRNA unbound and bound dwell times. For an asRNA with 8 nt of complementarity, we observed a shorter unbound time for the *Eco*RNAP compared with *Sce*RNAPII (1114.8 ± 89.8 s vs. 1310.7 ± 83.4 s; **Sup. Fig. S2**, **Table S1**). The bound state lifetimes were also very long and limited by the experimental duration (1 h) (**Table S2**).

To measure the bound state lifetimes of the 8-mer more accurately, we carried out single-molecule dissociation assays in which the asRNA was first bound to the RNAP–scaffold complex and unbound asRNA was removed by washing. We then monitored dissociation by imaging at specific time intervals over ∼4 h; intermittent imaging limits photobleaching of the Cy3 dye (**Fig. 2A, B**). We obtained the dissociation rate constant (*k*_off_) by fitting the colocalization ratio between asRNA and ECs (the fraction of ECs with bound asRNA) over time to a single-exponential function. The asRNA dissociated more slowly from *Eco* ECs (lifetime 245 ± 41 min; *k*_off_= 4.1 ± 0.7 × 10⁻³ min⁻¹) than from *Sce* ECs (164 ± 37 min; *k*_off_ = 6.1 ± 1.4 × 10⁻³ min⁻¹). To measure asRNA dissociation without RNAP, we used a nucleic-acid scaffold in which a 3’-Cy5-labeled RNA carrying the same 8-nt complementary sequence is annealed to a 5’-biotinylated DNA handle. The asRNA dissociated from both *Eco* and *Sce* ECs more slowly than from this scaffold (108 ± 15 min; *k*_off_ = 9.3 ± 1.3 × 10⁻³ min⁻¹), corresponding to ∼2.3-fold and ∼1.5-fold longer lifetimes, respectively. These results show that the RNA exit channels of *Eco*RNAP and *Sce*RNAPII stabilize exit-channel RNA duplexes against strand dissociation and prolong asRNA binding compared with a nucleic-acid only system.

**Figure 2.**
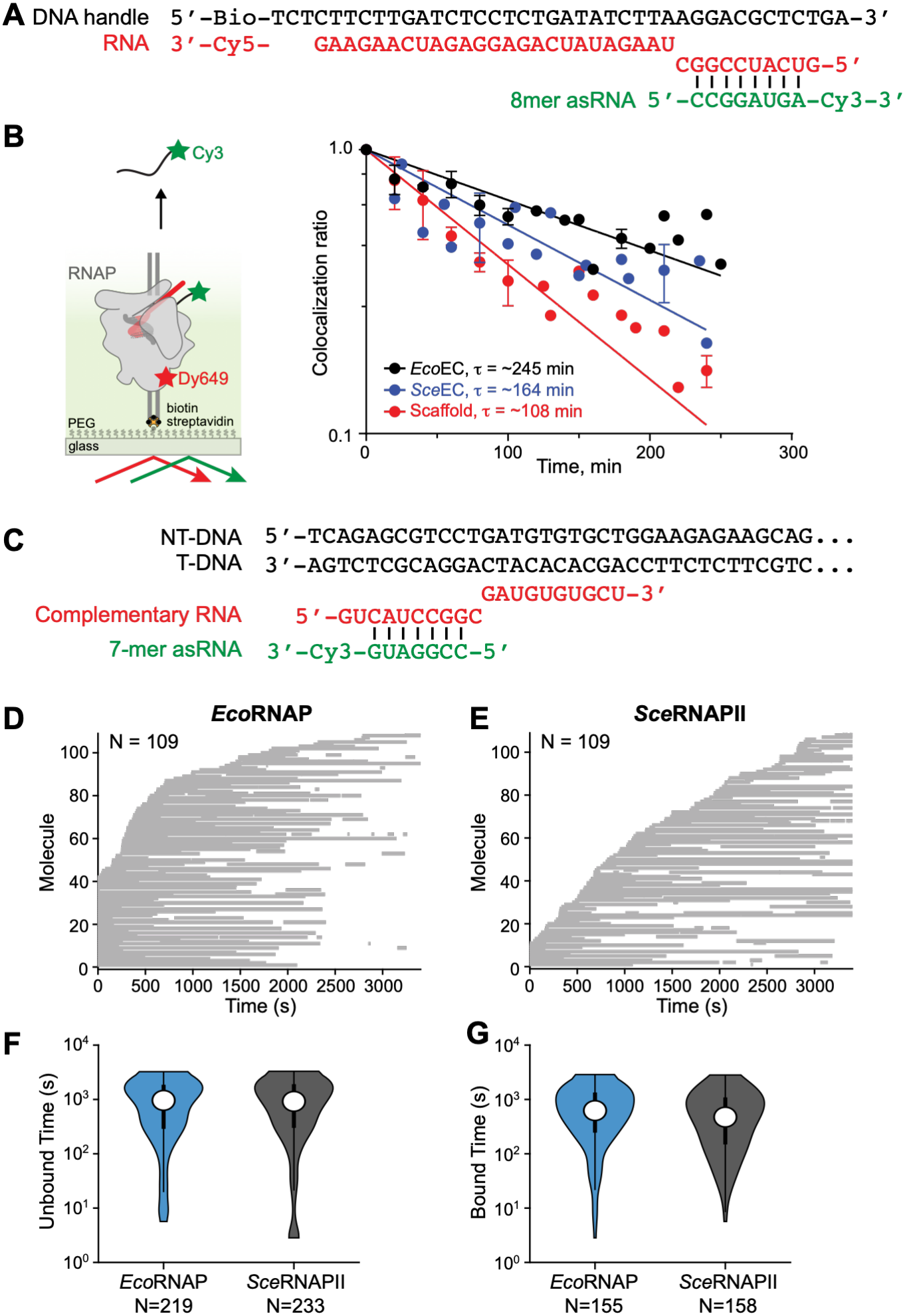
Long-Lived Duplexes Form in the RNA Exit Channels of both RNAPs. (**A**) Design of a nucleic acid-only mimic of the EC scaffold. (**B**) (Left) Illustration of a CoSMoS assay for monitoring asRNA dissociation from ECs. (Right) Changes in 8-mer asRNA colocalization with immobilized ECs or the nucleic acid-only scaffold over time. The y-axis is plotted on a log scale. (**C**) Nucleic-acid scaffold design for the CoSMoS assay with a 7-mer asRNA oligo. (**D**, **E**) Rastergrams illustrating the binding of the 7-mer asRNA to *Eco* (D) or *Sce* (E) ECs. The events were sorted based on the first asRNA arrival time. (**F**, **G**) Violin plots representing the dwell time distributions for unbound (F) and bound (G) events for the 7-mer asRNA to *Eco* or *Sce* ECs. Each violin plot is overlaid with a box plot that indicates the median (white circle) and interquartile range (thick lines).

We next shortened the asRNA from 8 to 7 nt of complementarity to facilitate kinetic measurements and determine the impact of duplex length (**Fig. 2C**). For both *Eco* and *Sce* ECs, we readily observed binding of the 7-mer asRNA to the complexes (**Fig. 2D**, **E**). For both ECs, we observed a subset of complexes that rapidly bound the asRNA within the dead time of the experiment (∼2 min; the events starting a t=0 in the rastergrams). We did not determine unbound times for these complexes. For the remaining ECs, shortening the duplex only slightly affected the unbound times of the asRNA on *Eco* or *Sce* ECs (1114 ± 75 s and 1120 ± 73 s, respectively at 1 nM asRNA; **Fig. 2F; Table S1**). The lifetimes of the bound states were more significantly decreased relative to those observed for the 8-mer (∼12–14 min compared to ∼164–245 min; **Fig. 2B, G**; **Table S2**). Although duplexes formed with the *Eco*ECs were still longer-lived (∼1.2 fold) than those formed on the *Sce*ECs, reducing the duplex length from 8 to 7 nt decreased the apparent lifetimes on ECs by more than a factor of 10. Even though both the *Eco* and *Sce* RNAPs can bind asRNAs within their exit channels to form duplexes, the lifetimes of the EC–asRNA complexes are dependent on the stabilities or lengths of the duplexes.

### Mismatches Prevent Exit Channel–Duplex Formation in *Sce*RNAPII

To further examine how sequence perturbations affect duplex formation, we introduced single mismatches into the 8-bp duplex at positions –15 (a GC pair) and –17 (an AU pair) relative to the RNA 3′ end, using the same 8-mer asRNA (**Fig. 3A**). Weakening the duplex in these ways tests how well each exit channel tolerates less stable and mismatched RNA structures.

**Figure 3.**
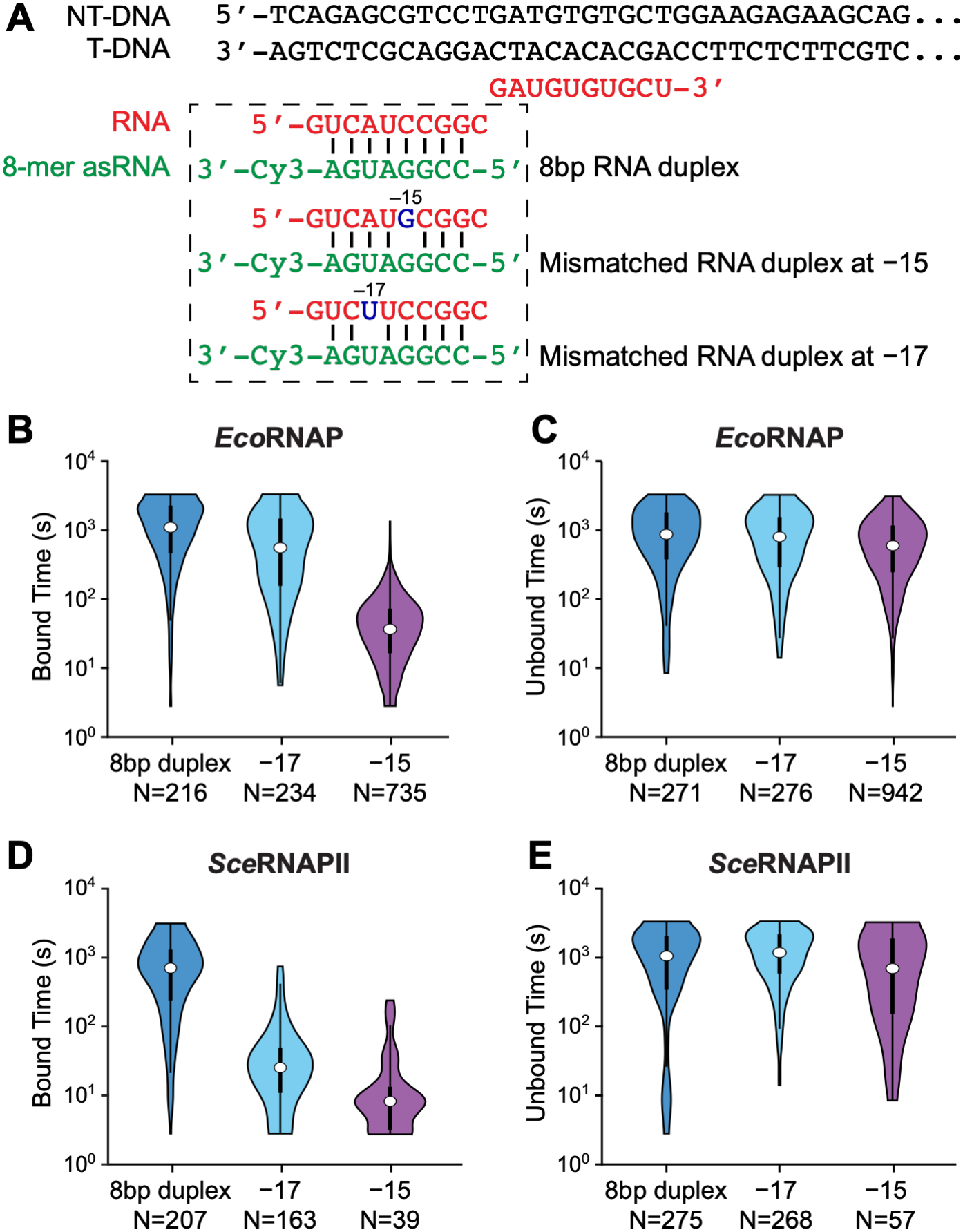
*Eco*RNAP, but not *Sce*RNAPII, Can Accommodate Mismatched Duplexes. **(A)** Nucleic-acid scaffold design for the CoSMoS assay with a complementary 8-mer asRNA oligo and those with mismatches at the -15 or -17 positions. (**B**, **C**) Violin plots representing dwell time distributions for bound (B) and unbound (C) events for complementary and mismatched 8-mer asRNAs for *Eco*RNAP. (**B**, **C**) Violin plots representing dwell time distributions for bound (B) and unbound (C) events for complementary and mismatched 8-mer asRNAs for *Sce*RNAPII. Each violin plot is overlaid with a box plot that indicates the median (white circle) and interquartile range (thick lines).

As expected, the mismatches reduced the bound times of the asRNA for both RNAPs and had less of an effect on unbound times (**Fig. 3B-E**; **Table S2**). The –15 mismatch, near the middle of the duplex, had a larger effect than the –17 mismatch, which lies near its upstream end. For *Eco*RNAP, mismatches reduced the observed bound dwell times from >1353 s for the fully complementary sequence (note that this is limited by the experimental observation window, *c.f.* **Fig. 2A**, **B**) to ∼856s for the -17 mismatch and ∼55 s for the –15 mismatch. A single mismatch at –17 in the 8-mer resulted in lifetimes similar to those observed for the 7-mer in *Eco* RNAP, whereas a single mismatch at the –15 position decreased the lifetime by a factor ≥25.

The effects were much more pronounced for *Sce*RNAPII (**Fig. 3B**, **D**; **Table S2**). A single mismatch at the –17 position reduced 8-mer asRNA binding lifetime a factor of ∼16, and a single mismatch at the –15 position effectively eliminated binding altogether. Combined with results comparing 7-mer and 8-mer asRNAs, these results indicate that stability of the RNAP–asRNA complex is highly sensitive to the composition of the RNA duplex and that the *Eco*RNAP is more tolerant of duplexes with mismatches than *Sce*RNAPII.

### Yeast 5′ Splice Sites are Unlikely to be Recognized within the Exit Channel of *Sce*RNAPII

In eukaryotes, RNA duplexes form co-transcriptionally between the 5′ end of U1 small nuclear RNA (snRNA), a component of the pre-mRNA splicing machinery, and 5′SS in the nascent pre-mRNA (11). These duplexes are relatively short (∼7 bp) and nearly always contain mismatches (21). The sequence at the 5′ end of U1 snRNA that pairs with the 5′SS is identical in yeast and humans, but the 5′SS consensus sequences differ. Mammalian 5′SSs are highly diverse, and their consensus [(A/C)AG|GURAGU; | indicates the exon, intron boundary] is complementary to the 5′ end of U1 snRNA (22). In contrast, yeast 5′SSs are more stringently conserved within the intron with a consensus of |GUA<u>U</u>GU, which includes a mismatch between the snRNA and 5′SS at the +4 position (underlined) (23).

Since U1 snRNP is known to bind to yeast pre-mRNAs co-transcriptionally (24, 25), we wondered if the RNAPII exit channel could stabilize a snRNA/5′SS interaction. We measured binding of a U1 snRNA mimic corresponding to the 5′ end of yeast U1 snRNA (1 nM) to *Sce*ECs whose nascent RNA carried the yeast consensus 5′SS (<u>G</u>|GUAUGU). (**Fig. 4A**) This 5′SS also has a –1G, which would form an additional base pair to the U1 snRNA mimic and is commonly found at exon–intron boundaries in yeast pre-mRNA (26). As a control, we used ECs whose nascent RNA instead carried a sequence fully complementary to the mimic (complementary RNA), which forms a 10-bp duplex in the same register.

**Figure 4.**
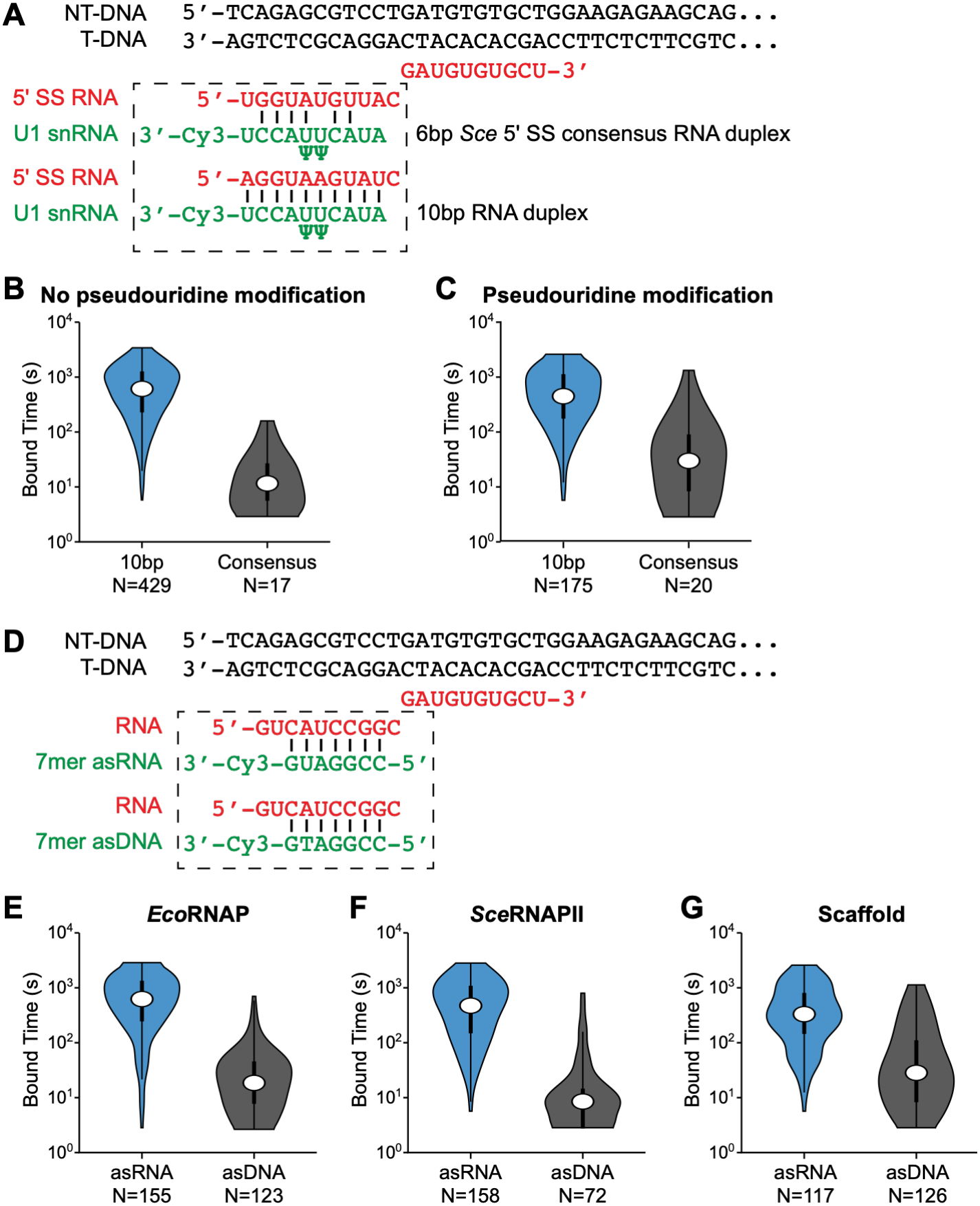
Mismatched 5’SS and asDNAs do not Form Stable RNA Duplexes with *Sce* RNAPII. (**A**) Nucleic-acid scaffold design for the CoSMoS assay with the nascent RNA encoding either a *Sce* consensus 5’SS (6bp) or a sequence complementary to the U1 snRNA (10bp). The positions of pseudouridine modifications (Ψ) in the U1 snRNA are noted. (**B**, **C**) Violin plots showing the distributions of bound times for the uridine-containing (B) and pseudouridine-containing (C) U1 snRNA mimics. (**D**) Nucleic-acid scaffold design for the CoSMoS assay with a complementary 7-mer asRNA or asDNA oligo. (**E-G**) Violin plots representing dwell time distributions for bound (B) events for *Eco* (E) and *Sce* ECs (F) or a scaffold mimic (G; *c.f.*, Fig. 2A). Each violin plot is overlaid with a box plot that indicates the median (white circle) and interquartile range (thick lines).

The U1 snRNA mimic showed minimal colocalization with ECs containing the yeast consensus 5′SS. Binding was detected on only 2% of these ECs, compared with 37% of ECs containing the complementary RNA, and this level of binding is similar to background in control experiments (3% with the U-tract RNA; **Fig. 4B**, **C**, **Table S3**). What events were observed were also transient, consistent with background signals. In contrast, the fully complementary nascent RNA readily bound the U1 snRNA mimic and formed long-lived complexes (831 ± 40 s). Similar results were seen when conserved, pseudouridine modifications (Ψ) were included in the U1 snRNA mimic. Pseudouridines are thought to stabilize RNA duplexes by potentially enhancing base stacking, by the introduction of a new hydrogen bond donor on the non-Watson-Crick face of the duplex, or both (27-29). We did not observe any enhancement of the lifetime for the Ψ-containing U1 snRNA mimic to the fully complementary RNA in the EC relative to the uridine-containing mimic (**Fig. 4B**, **C****; Table S3**). Our results indicate that base pairing interactions alone are unlikely to permit 5′SS recognition within the RNAPII exit channel in yeast for consensus splice sites. Nonetheless, it is possible that highly complementary sequences such as those found in some human 5′SS could be recognized in this manner.

### The exit channels of *Eco*RNAP and *Sce*RNAPII Prefer RNA–RNA Duplexes

Previous ensemble experiments with *Eco*RNAP showed that antisense DNA oligonucleotides (asDNAs) stimulated pausing significantly less than asRNAs of identical length and base-pairing potential (30). However, those experiments could not distinguish whether this difference reflected a failure of asDNAs to form DNA–RNA duplexes within the exit channel or a failure of these duplexes to increase pause duration once formed.

To measure asDNA binding directly, we used Cy3-labeled 7-mer asDNAs (1 nM) that target the same positions of the nascent RNA as the 7-mer asRNA (**Fig. 4D**). The 7-mer asDNA bound fewer ECs than the asRNA did: the colocalization percentages to ECs were 7% and 8% for *Eco* and *Sce* complexes, respectively, compared with 13% and 20% for the corresponding asRNAs. Moreover, asDNA binding events on ECs were much shorter than asRNA binding events, and their distributions were best fit using two exponential terms compared with only a single exponential for the asRNAs (**Fig. 4E**, **F**; **Table S2**). Although the fitting supported formation of some long-lived complexes between the ECs and asDNAs, the majority (∼90% based on the amplitudes) were comparatively short-lived and lasted only 10s of seconds compared with 100s of seconds for the asRNAs.

Together, these data indicate that for both RNAPs the exit channel preferentially interacts with RNA–RNA duplexes. These results also help explain the earlier ensemble findings. Kolb et al. (2014) found that full pause stabilization required an RNA–RNA duplex of at least 8 bp but a longer DNA–RNA duplex of at least 11 bp. Our data indicate that the weaker effect of asDNAs arises at least in part because DNA–RNA duplexes do not form stably in the exit channel. One possible basis for this preference is duplex geometry (30). The exit channel accommodates the pause hairpin stem as an A-form RNA helix (3), whereas DNA–RNA duplexes can adopt a geometry intermediate between A- and B-form (31).

### RNA Duplexes in the Exit Channel Decrease Pausing by *Sce*RNAPII

In *Eco*RNAP, an asRNA duplex formed at the position of the pause hairpin stem prolongs pausing, as the pause hairpin itself does (32). To test how an exit-channel duplex affects pausing by *Sce*RNAPII, we reconstituted *Sce*RNAPII on either a *his* pause nucleic-acid scaffold like that used in the CoSMoS assays or a scaffold based on the HIV-1 pause, which has been studied extensively with mammalian RNAPII (10, 33) (**Fig. 5A**, **Sup. Fig S3A**). In both cases, ECs were assembled upstream of the pause sites, the nascent RNAs were then radiolabeled by extension to the pause sites in the presence of [α-³²P] CTP before addition of asRNA, and then transcription was resumed by addition of NTPs. We then quantified the decreases of the RNA signals at the pause sites by denaturing polyacrylamide gel electrophoresis (PAGE) and fit the data to determine pause lifetime and strength relative to ECs without asRNA (**Fig 5B**, **Sup. Fig. S3B**.).

**Figure 5.**
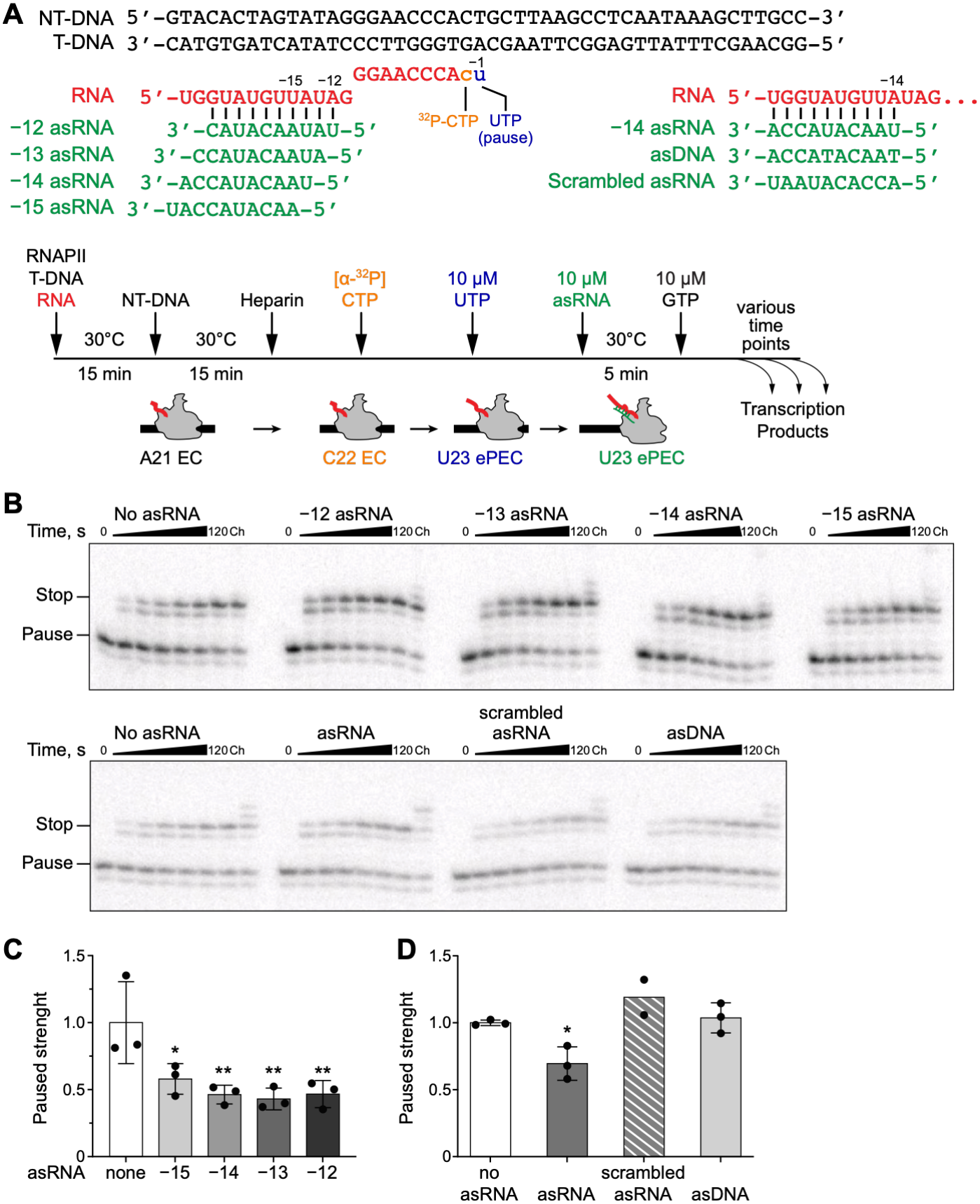
Nascent RNA duplex formation decreases pausing by *Sce*RNAPII. (**A**) (Top) Nucleic acid scaffold for the transcription pause assay based on the HIV pause signal. Experiments tested the positioning of the duplex from -12 to -15 relative to the active site or the impact of a scrambled asRNA control or asDNA. (Bottom) Experimental steps in the pausing assay. RNA was labeled by incorporation of [α-^32^P] CMP and extended to the pause position at U23, then allowed to transcribe until U27 by addition of GTP. (**B**) Representative gels of transcription pausing by *Sce* RNAPII with asRNAs ranging from -12 to -15 (Top) or with asRNA vs. as DNA (Bottom). (**C**) Quantitation of relative pause strength from *Sce*RNAPII with different asRNAs or without asRNA the HIV pause signal. (**D**) Quantitation of pause strength from *Sce*RNAPII with asRNAs, a scrambled asRNA, or asDNA. For panels C and D, bars show the mean ± SD for three replicates except for the scrambled asRNA control in panel D in which only two replicates were used. *, *P* < 0.05; **, *P* < 0.01 versus the samples with no asRNA as determined by a repeated-measures one-way ANOVA matched by experiment date with Dunnett’s multiple-comparisons test.

For both pause signals, we observed a decrease in pause strength upon addition of the asRNAs. Multiple RNA duplex registers were able to reduce pause strength by ∼50% since similar results were obtained with asRNAs whose 5′ ends were positioned from –13 to –9 or –15 to –12 relative to the RNA 3′ nt (**Fig. 5C, Sup. Fig. 3C**). These results show that an exit-channel duplex decreases pausing by *Sce*RNAPII, in contrast to the increase in pausing it causes for *Eco* RNAP (3).

We next asked whether the decrease in pausing results from duplex formation rather than from a nonspecific effect of the oligonucleotide on RNAP. We compared the – 14 asRNA effect on the HIV-1 pause scaffold with two controls (**Fig. 5A**, right). The first was a scrambled asRNA with the same base composition, which cannot form a stable duplex with the nascent RNA. The second was an asDNA of the same sequence, which can form a 10-bp DNA–RNA duplex at the same position. The asRNA decreased pause strength but neither the scrambled asRNA nor the asDNA significantly changed pausing (**Fig. 5B**, **D**). Thus, inhibition of pausing requires base pairing between the oligonucleotide and the nascent RNA, and a corresponding asDNA does not reproduce the effect of an RNA–RNA duplex. This result agrees with our single-molecule experiments, in which the exit channels of both RNAPs stably bound asRNAs but asDNAs (**Fig. 4**). It also agrees with the weaker (but opposite) effect of DNA–RNA duplexes on pausing by *Eco*RNAP (30).

### An Exit Channel Duplex Inhibits Backtracking by *Sce*RNAPII

Nascent RNA structure that forms immediately behind RNAP can resist backtracking and promote forward translocation, as shown for both bacterial RNAP and RNAPII (34). To test whether an exit-channel duplex decreases pausing by *Sce*RNAPII in this way, we measured the ability of an asRNA to prevent *Sce*RNAPII backtracking. We detected backtracking using the intrinsic RNA cleavage activity of RNAPII, which, in the absence of TFIIS, hydrolyzes an internal phosphodiester bond of the nascent RNA when backtracking places it in the active site (9). We reconstituted *Sce*RNAPII on a scaffold containing the *E. coli bglF* pause sequence since this sequence has previously been used to measure backtracking by *Sce*RNAPII (35). ECs radiolabeled at C18 were extended to the C22 pause site with CTP and UTP, with or without an asRNA able to form an 8-bp duplex with the nascent RNA (**Fig. 6A**). After 10 min to allow the ECs to equilibrate among translocation registers, we initiated intrinsic cleavage by adjusting the ECs to pH 9.0 and 20 mM Mg²⁺.

**Figure 6.**
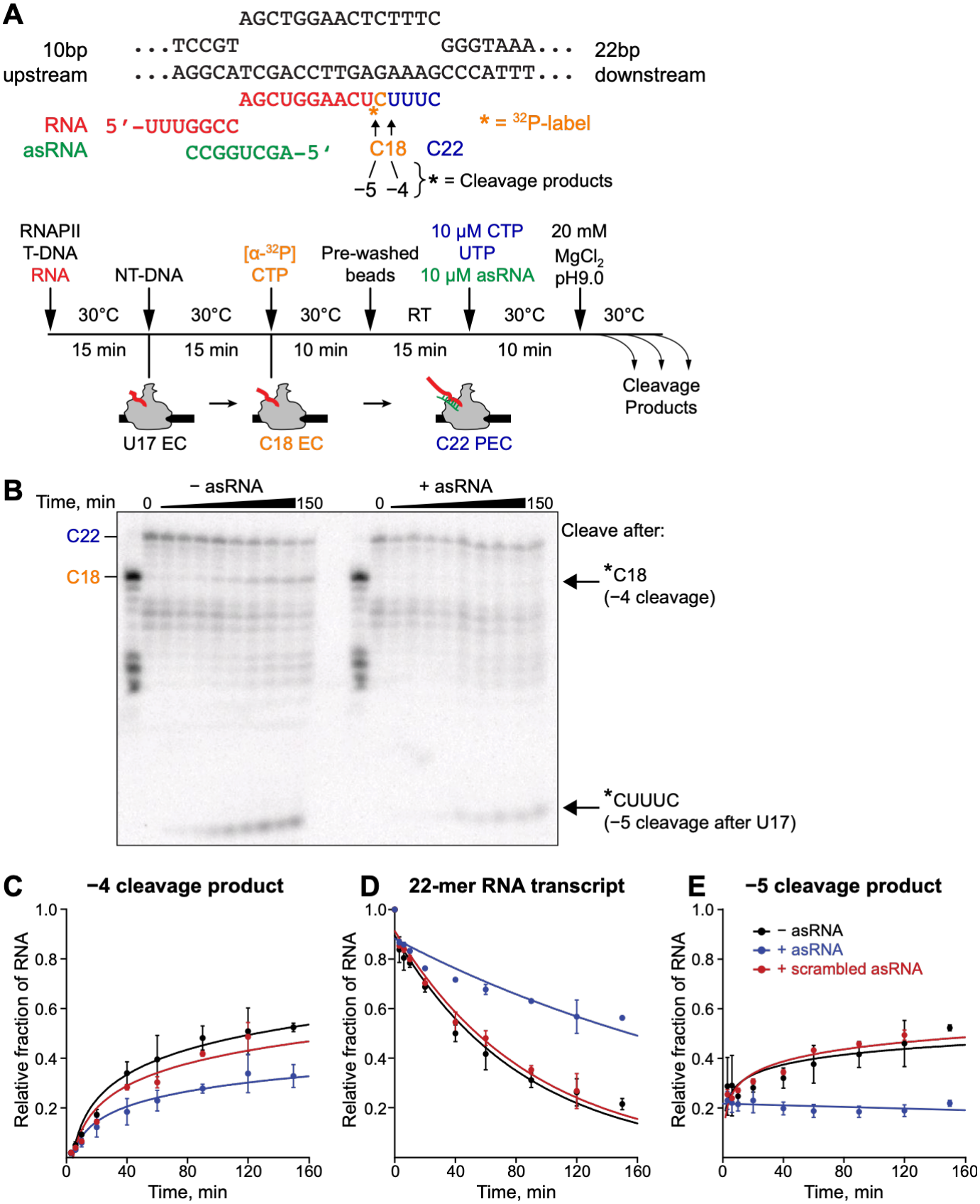
Nascent RNA duplex structure reduces RNA hydrolysis by backtracked *Sce*RNAPII ECs. **(A)** (Top) Nucleic acid scaffold for the RNA hydrolysis assay using the *E. coli bglF* backtrack pause signal. (Bottom) Experimental steps in the backtrack cleavage assay. RNA was labeled by incorporation of [α-^32^P] CMP and extended to the pause position, then allowed to equilibrate among various backtrack registers. Cleavage was initiated by addition of Mg^2+^ in pH 9.0 buffer. (**B**) Representative gel of Intrinsic cleavage by *Sce*RNAPII with or without asRNA. (**C-E)** Quantitation of relative amounts of cleavage products formed over time from backtracked ECs with asRNA or scrambled asRNA or without asRNA.

Two cleavage products were detected, corresponding to removal of 4 or 5 nt from the 3’ end of the C22 RNA (**Fig. 6B**). Cleavage at –4 yielded a radiolabeled RNA that co-migrates with C18 RNA. Cleavage at –5, after U17, released the 3′ fragment *CUUUC, which carries the radiolabel at C18, while the 5′ fragment that remains in the EC is unlabeled. Formation of the exit channel duplex slowed cleavage of the C22 RNA (**Fig. 6B**). It also reduced accumulation of both cleavage products. The –4 product reached ∼0.3 of total RNA with the asRNA versus ∼0.5 without it, and the –5 product did not accumulate above background (**Fig. 6C-E**; **Table S4**). In contrast, a scrambled asRNA had little effect on cleavage of the C22 RNA or on either cleavage product, showing that inhibition requires base pairing between the nascent RNA and asRNA. Thus, an exit-channel duplex positioned where it stimulates swiveling and pausing of *Eco* RNAP (3) instead inhibits backtracking by *Sce*RNAPII. We conclude that nascent RNA structure in the RNAPII exit channel likely decreases pausing by acting as a steric barrier to backtracking.

### A U1 snRNA Mimic Can Decrease Pausing by *Sce*RNAPII if Fully Paired to the Nascent RNA

Finally, since we noted that the U1 snRNA mimic could only form stable complexes with *Sce* ECs when extensive complementarity was present with the exit channel RNA, we tested if this also correlated with any ability to change pause lifetime. We modified the 5′ region of the nascent RNA in the HIV-1 pause scaffold to carry either the human (*Hsa*, 9 bp of complementarity) or the yeast (*Sce*) consensus 5′SS (6 bp of complementarity with an internal mismatch) (**Fig. 7A**). We then assayed pausing in the presence or absence of a U1 snRNA mimic oligo lacking the pseudouridine modifications.

**Figure 7.**
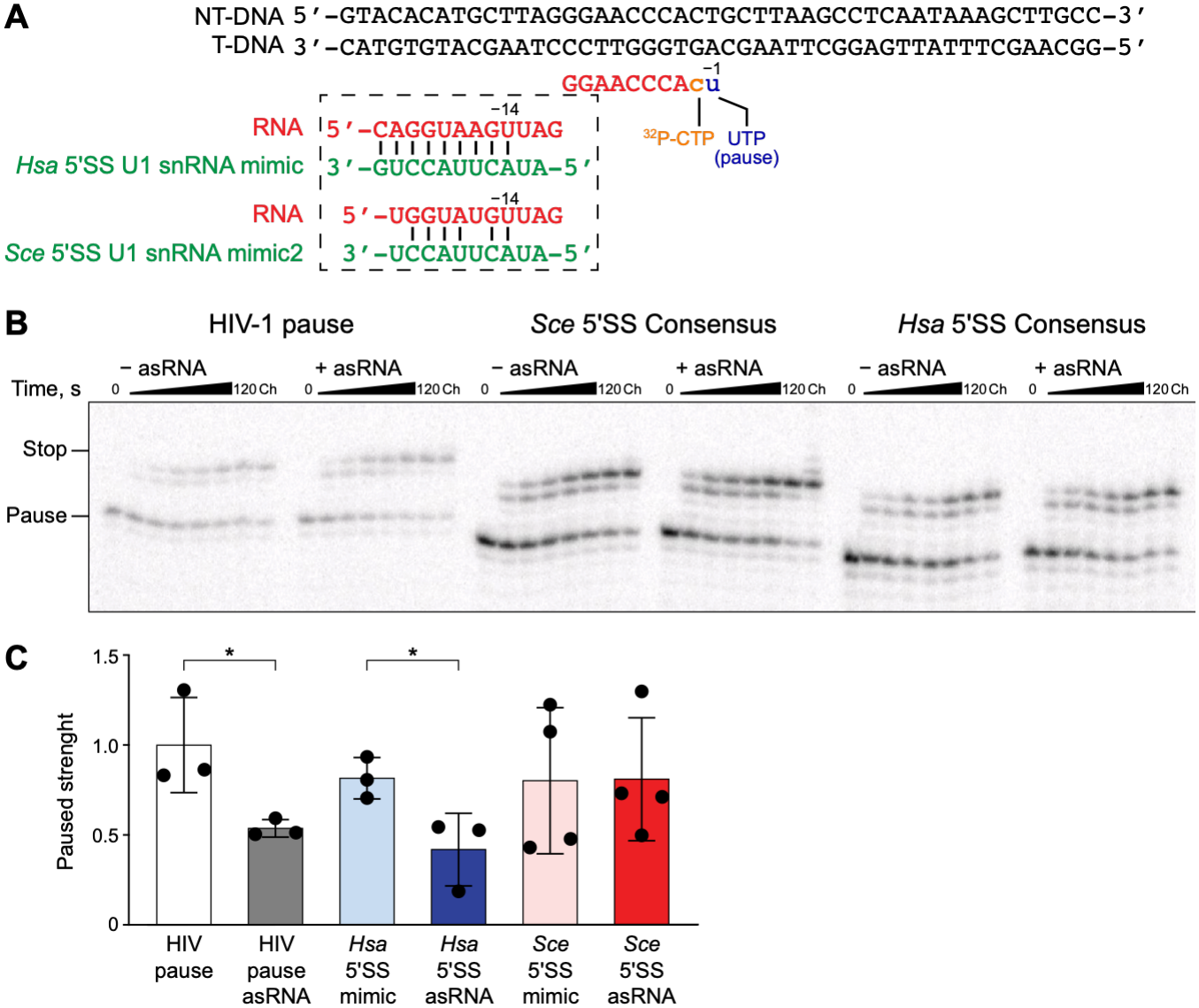
Human-like but not Yeast-like 5’SS Reduce *Sce*RNAPII Pausing in the presence of a U1 snRNA mimic. (**A**) (Top) Nucleic acid scaffold for the transcription pause assay based on the HIV pause signal. Experiments tested the impact of a nascent RNA complementary to the U1 snRNA (similar to the human (*Hsa*) 5’SS consensus sequence) versus a nascent RNA containing a yeast-like 5’SS consensus sequence with a mismatch. The experimental setup is as shown in Fig. 5A. (**B**) Representative gels of transcription pausing by *Sce*RNAPII with nascent RNAs harboring *Sce* or *Hsa* 5’SS consensus sequences. (**C**) Quantitation of relative pause strength from *Sce*RNAPII with different splice site consensus sequences or the HIV pause asRNA used in Fig. 5. Bars show the mean ± SD for three to four replicates. *, *P* < 0.05 versus the samples with no asRNA as determined by a repeated-measures one-way ANOVA matched by experiment date with Dunnett’s multiple-comparisons test.

The U1 mimic was able to decrease the pause strength and lifetime about 50% (26.5 s vs. 51.7 s without the mimic) when the nascent RNA contained the human consensus 5’SS sequence (**Fig. 7B, C**). In contrast, the *Sce* U1 mimic had no effect on pausing (51.3 s vs. 50.8 s). This result agrees with our single-molecule experiments, in which no duplex was detected between the U1 snRNA mimic and the yeast consensus 5’SS in the *Sce* RNAP II exit channel, whereas a fully complementary RNA formed a stable duplex.

## DISCUSSION

Using a combination of single-molecule and bulk transcription assays, we have examined how *Eco*RNAP and *Sce*RNAPII enzymes interact with asRNAs complementary to the nascent transcript occupying the RNA exit channel. For both RNAPs, asRNAs, but not asDNAs, were able to overcome the steric constraints of the exit channels to form predominantly long-lived complexes with the RNAPs. The exit channels also likely impeded complete dissociation of the asRNAs since once bound, the asRNAs exhibited longer lifetimes to the ECs than to nucleic acid–only scaffolds. Although these asRNA complexes were dependent on base pairing, *Eco*RNAP and *Sce*RNAP II differed dramatically in their tolerance for mismatches within the exit-channel duplex. Mismatches decreased (or nearly eliminated) observable binding lifetimes to a much greater extent on *Sce*RNAPII. We conclude that for both enzymes the RNA exit channel is permissive to duplex formation but this is dependent on the stability of the duplex, presence of mismatches, duplex conformation, or both.

In addition to different tolerances for mismatched duplexes, the RNAPs also differed in how duplex formation impacted pausing. In *Eco*RNAP, an exit-channel duplex prolongs pausing by stabilizing the swiveled conformation of RNAP, which allosterically inhibits trigger-loop folding (3, 4). Our results suggest that this pause-stimulating swiveling may not occur in *Sce*RNAPII since asRNAs reduced pausing rather than prolonging it. Instead, an RNA structure that forms in or near the RNAPII exit channel may act as a steric barrier that blocks backtracking. Backtracking moves RNAP upstream and threads the nascent RNA back into the exit channel, so a duplex in or near the channel could prevent this movement and favor forward translocation (32). This model would explain why the duplex inhibited pausing at each position tested. It also makes a testable prediction: ECs carrying an exit-channel duplex should backtrack less than ECs without one. Our experiments confirm this prediction.

These results have implications both for understanding how cells use nascent RNA structure to regulate gene expression and for how particular RNA sequences may or may not be recognized during transcription. In bacteria, nascent RNA structures play extensive roles in regulation of gene expression by directly (*e.g.*, via riboswitch–ligand binding) or indirectly *(e.g*., via ribosomes engaged in translation) connecting RNA folding to cellular and environmental conditions. An intimate interplay of RNA folding patterns that can promote RNAP pausing and termination while also providing time windows for nascent RNA folding appears to have driven co-evolution of bacterial RNAP and RNAP–RNA structure interactions to include stabilization by swiveled conformations (*i.e.*, hairpin-stabilized pauses).

In contrast, eukaryotic RNAPII pausing appears to mainly involve changes in RNA translocation dynamics (*e.g.*, backtracking) such that nascent RNA structures act to inhibit pausing when formed immediately upstream of the RNA–DNA hybrid. These inhibitory effects on backtracking are also observed in bacterial RNAP depending on the position of the RNA structure. However, hairpin-stabilization of pausing when structures form in the RNA exit channel appears to have evolved in bacteria but not in eukaryotes. Rather, in eukaryotes, RNA structures may connect to transcript elongation by either allowing or inhibiting backtracking.

Recently, Schärfen and coworkers developed co-transcriptional structure tracking (CoSTseq) to analyze nascent RNA structure forming during transcription in yeast (36). The authors found at the transcriptome-level that RNAs within the predicted exit channel region were also highly reactive to DMS, which indicates that they are not in a base paired conformation and likely lack duplex structure. However, DMS reactivity rapidly decreased past the exit-channel region. This indicates that RNA structures were readily forming near, but not inside, the exit channel, consistent with a role in allowing or inhibiting backtracking depending on proximity to RNAPII. The findings of Schärfen et al. are consistent with our data, which suggest that only highly complementary duplexes (lacking mismatches) would be tolerated by *Sce*RNAPII within the exit channel. Even in *E. coli* where exit-channel duplexes are well documented, they form at a small fraction of pause sites (37). It is unclear that a similar low frequency of formation would be evident in the aggregated *Sce*RNAPII nascent RNA CoSTseq profiles if formation instead leads to a decrease in pause dwell time and only subset of transcribed positions on highly abundant mRNAs are detected.

In addition to intramolecular duplex formation, it is possible that exit channel RNAs could be subject to intermolecular duplex formation. 5’SS recognition occurs by intermolecular duplex formation between the RNA transcript and the U1 snRNA, and U1 snRNP can associate with RNAPII complexes near the exit channel (8, 12, 13). Moreover, the 5’ end of the snRNA and the corresponding snRNP proteins in this region are conformationally dynamic and/or labile (38, 39). Therefore, it is conceivable that the 5’ end of the U1 snRNA may be able to enter the RNAP II exit channel and surveil the newly produced RNA for splice sites much the same way as the asRNAs used in these experiments.

In our experiments, the *Sce* RNAP was not permissive of stable binding by a U1 snRNA mimic to nascent RNAs harboring yeast-like 5’SS, which nearly always contains a mismatch within the duplex. Although this does not preclude such a recognition mechanism occurring between the intact *Sce* U1 snRNP and RNAP II, it does suggest that recognition occurring at this stage would not benefit from any additional stabilization imparted by the exit channel and is similarly unlikely to influence *Sce*RNAPII pause duration. This is consistent with single molecule RNA sequencing work from yeast showing that RNAPII pausing was unlikely to be impacting splicing kinetics and that pausing on intron-containing genes was found predominantly within 3’ exons (40).

However, we did observe that the U1 snRNA mimic RNA could associate readily and stably with *Sce* ECs containing a complementary sequence. These types of 5’SS are rare in yeast since they can be inhibitory to pre-mRNA splicing (41) but are much more similar to the human consensus sequence (which is not inhibitory) (42). Although humans have an incredibly diverse array of 5’SS that are used by the splicing machinery (21), it is interesting to note that both initial and terminal introns in human genes tend to have stronger 5’SS signals and increased complementarity to the U1 snRNA (43). In these particular cases, it is possible that exit channel 5’SS recognition may help to facilitate early and late splicing events and, by modulation of pausing and backtracking of RNAP II, explain some U1 snRNP-dependent features of RNAP II activity (14, 15).

## SUPPLEMENTARY DATA

Supplementary Information accompanies this article.

## ACKNOWLEDGEMENTS

We thank Laura Vanderploeg for help in figure preparation, and members of the Hoskins and Landick laboratories for constructive feedback and discussion.

## AUTHOR CONTRIBUTIONS

Conceptualization: JZ, MZP, RL, and AAH; Investigation and Analysis: JZ, MZP, and CIW; Writing and Editing: JZ, RL, and AAH; Funding acquisition and administration: RL and AAH.

## MATERIALS AND METHODS

### RNAP purification and labeling

The yeast strain AAH3432 for natively purifying SNAP-tagged *Sce*RNAPII was constructed by integrating a fast SNAP (fSNAP) tag at the C-terminal end of the Rpb1 subunit through homologous recombination (18, 44, 45). SNAP-tagged RNAPII was purified via the tandem-affinity tag on the Rpb3 subunit using a two-step purification protocol as previously described (46). Briefly, cells collected from 6 L of 2× YAPDT culture were lysed through cryogenic grinding using a Retsch Mixer Mill. The cell lysate was adjusted with ammonium sulfate and clarified by ultracentrifugation, after which the supernatant was purified on IgG Sepharose 6 resin (GE Healthcare). The combined eluted fractions were incubated with TEV protease overnight. SNAP-Surface® 649 dye (New England BioLabs) in DMSO was added to the protein solution at a 2:1 molar ratio of dye to RNAPII and incubated overnight at 4 °C. The labeled protein was further purified on a 5-mL MonoQ anion exchange column (GE Healthcare) to remove excess dye. RNAPII-containing fractions were collected and transferred into RNAPII storage buffer (20 mM Tris-HCl pH 8.0, 10% v/v glycerol, 40 mM KCl, 5 mM MgCl₂, 5 mM DTT), then stored at −80 °C until use. We note that PMSF can sometimes inhibit fSNAP tag labeling and can be omitted.

SNAP-tagged *Eco*RNAP, carrying an fSNAP tag at the C-terminal end of the β’ subunit, was expressed from plasmid pRM775 in BL21(DE3) cells. BL21 cells harboring pRM775 were grown at 37 °C in LB medium containing kanamycin (50 µg/mL) until OD₆₀₀ reached 0.6, after which IPTG was added to a final concentration of 1 mM. Cells were harvested after induction and lysed by sonication. Following removal of cell debris by centrifugation, DNA-binding proteins including target RNAPs were precipitated by addition of polyethylenimine (PEI, Sigma-Aldrich) to 0.6% (w/v) final concentration. The crude RNAP extract was subjected to sequential FPLC purifications using Ni²⁺-affinity (HisTrap FF 5 mL, GE Healthcare Life Sciences) and heparin-affinity (Heparin FF 5 mL, GE Healthcare Life Sciences) chromatography. SNAP-Surface® 649 dye in DMSO was then added at a 2:1 molar ratio of dye to RNAP and incubated overnight at 4 °C, and excess dye was removed by gel filtration chromatography. The labeling efficiency was determined by UV-visible spectroscopy. The labeled RNAP was dialyzed into RNAP Storage Buffer (10 mM Tris-HCl, 25% v/v glycerol, 100 mM NaCl, 100 μM EDTA, 1 mM MgCl₂, 20 μM ZnCl₂, 10 mM DTT).

All DNA and RNA oligonucleotides were obtained from Integrated DNA Technologies and purified before use by denaturing PAGE and/or DEAE Sepharose resin (Bio-Rad) (**Table S5**). NTPs and [³²P]-labeled NTPs were obtained from Promega and PerkinElmer, respectively.

### Single Molecule Data Acquisition

Microscope slides (24 mm × 60 mm, #1.5, GoldSeal) and cover slips (25 mm × 25 mm, #1.5, Corning) were cleaned using 2% v/v Micro-90, 100% ethanol, and 1 M KOH, with rinsing between each solution using Milli-Q water. After the final rinse, slides were dried with high-purity nitrogen (NI UHP300, Airgas) and aminosilanized with Vectabond (NC9280699, Fisher Scientific). Slides were then passivated by overnight incubation with a mixture of mPEG-SVA (MPEG-SVA-5K, Laysan Bio) and mPEG-biotin-SVA (BIO-PEG-SVA-5K, Laysan Bio) in a 1:100 w/w ratio in 100 mM NaHCO₃ buffer.

Single molecule data were collected on a custom-built micro-mirror total internal reflection fluorescence microscope system as previously described (20, 26, 38). Each experiment utilized 532 nm (CrystaLaser) and 633 nm (Power Technology Inc.) lasers for fluorophore excitation, and a 785 nm laser (Power Technology Inc.) for continuous focal plane drift correction (TIRF-Lock, Mad City Labs). Laser powers were measured before each video (532 nm: 900–1400 μW; 633 nm: 800–1400 μW; 785 nm: 250 μW) at a point prior to the objective in the optical path. All imaging was controlled with Micro-Manager 2.0, and the TIRF-Lock was controlled with LabView. All images were collected with 2×2 pixel binning and active hot pixel correction.

Scaffolds for single-molecule experiments were reconstituted as described below for the transcription assays, except that the template strand carried a 5’ biotin for surface immobilization. Briefly, Dy649-labeled *Eco*RNAP or *Sce*RNAPII (30 nM final concentration) was incubated with the nucleic acid scaffold (10 nM) at 30 °C for 15 min, followed by incubation with non-template DNA (50 nM) at 30 °C for 15 min. For the non-complementary control, the asRNA target sequence in the nascent RNA was replaced with a U-tract. For experiments without RNAP, a 3’-Cy5-labeled RNA carrying the same asRNA target sequence was annealed to a 5’-biotinylated DNA handle.

The flow lane on the microscope slide was washed with 0.2 mg/mL streptavidin (SA10-10, Agilent; 50 μL) for 2 min, followed by washing with 20 mM Tris-HCl pH 8.0 to remove unbound streptavidin. Reconstituted *Eco* or *Sce* RNAP complexes were diluted to 12.5 pM in transcription buffer (20 mM Tris-HCl, pH 8.0, 40 mM KCl, 5 mM MgCl₂, 1 mM DTT, 0.1 mg/mL BSA, 5 mM protocatechuic acid (PCA), 1 U/mL protocatechuate dioxygenase (PCD), 1 mM trolox, 2% v/v DMSO) and incubated in the flow lane for 4 min, followed by another wash with imaging buffer. A solution (100 µL) containing asRNA or asDNA oligonucleotide (1 nM) in imaging buffer was then added, and alternating laser excitation imaging was performed using the following excitation scheme: the 532 nm and 633 nm lasers were alternately turned on (1 s/frame) to capture images with an ∼0.5 s lag between each image for 1 h.

For measurement of long-lived bound states, the 8-mer asRNA (1 nM) was first bound to immobilized ECs or to the scaffold without RNAP for 5 min at room temperature, and unbound asRNA was removed by washing with imaging buffer. Dissociation was then monitored by imaging at 15–20 min intervals over ∼4 h, rather than continuously, to limit photobleaching of Cy3.

### Single Molecule Data Analysis

Raw TIFF stacks from Micro-Manager 2.0 were processed using custom code written in MATLAB. The 532 nm channel (RNA) was mapped to the 633 nm channel (surface-tethered RNAP) and images were drift corrected as described (38). Areas of interest (AOIs) containing single molecules were detected in the 633 nm channel by averaging the first five frames and performing a generalized likelihood ratio test on the resulting image. Fluorescence trajectories of each AOI in both 633 nm (surface-tethered RNAP, Dy649; Cy5 for experiments without RNAP) and 532 nm channels (solution asRNA or asDNA binding, Cy3) were first idealized using vbFRET (47). The durations of bound and unbound events (dwells) were extracted from the idealized trajectories. Unbinned dwell time distributions were treated as mono- or bi-exponential distributions, and the underlying parameters of each distribution were estimated using maximum likelihood estimation and models evaluated using a log likelihood ratio test as described (38).

Mean dwell times were calculated as follows. For distributions described by a single exponential, the mean dwell time is the fitted time constant (τ) ± the standard error of the fit. For distributions requiring two exponential terms, the mean dwell time is the amplitude-weighted mean, A₁τ ₁ + (1 − A₁)τ ₂, where A₁ is the fraction of events in the fast component, with errors propagated from the fit parameters.

The binding ratio was defined as the fraction of AOIs with at least one detectable binding event in the 532 nm channel during the 1 h recording. For the dissociation experiments, the colocalization ratio at each time point was calculated as the fraction of AOIs with bound asRNA, normalized to the first time point. Colocalization ratios were fit to a single exponential decay to obtain the dissociation rate constant (k_off_) and the corresponding lifetime.

### Transcription Pause Assays

Template DNA (T-DNA, #11613, 20 µM) was annealed to RNA (#12644, 10 µM) in transcription buffer (TB; 20 mM Tris-HCl, pH 8.0, 40 mM KCl, 5 mM MgCl₂, 1 mM DTT) as described previously to form nucleic-acid scaffold 1. RNAPII (300 nM) was incubated with the scaffold (100 nM) at 30 °C for 15 min in TB, followed by non-template DNA (NT-DNA; #11614, 500 nM) at 30 °C for 15 min to complete EC reconstitution. Heparin (100 µg/mL) was added and incubated for 5 min at 30 °C. The RNA was radiolabeled with [α-³²P]CTP for 3 min at 30 °C, then extended with UTP (1 µM) for 3 min at 30 °C to form labeled U23 ECs. TB (control) or antisense RNA oligos (10 µM final unless indicated otherwise) were added and incubated at 30 °C for 10 min. Transcription was resumed with 10 µM each of GTP, CTP, and UTP at 30 °C, and samples were withdrawn at 0, 15, 30, 45, 60, 90, and 120 s into an equal volume of 2X stop solution (8 M urea, 30 mM Na₂EDTA, 90 mM Tris-borate buffer, and 0.05% each bromophenol blue and xylene cyanol). After the final time point, ATP, CTP, UTP, and GTP (1 mM each final) were added to chase active ECs out of the pause state. For the U1 snRNA mimic experiments, the 5′ region of the RNA was replaced with the human or yeast consensus 5′ splice site and the corresponding U1 mimic (10 µM) was used in place of the antisense RNA.

Samples were heated for 2 min at 95 °C and separated by electrophoresis through a denaturing 15% polyacrylamide (19:1 acrylamide:bisacrylamide), 8 M urea gel in 0.5X TBE buffer. Gels were exposed to PhosphorImager screens, scanned with a Typhoon PhosphorImager, and quantitated using ImageQuant software (GE Healthcare). RNA in each lane was quantitated as a fraction of the total RNA in that lane and corrected for the unreacted fraction remaining in the chase lane. Pause lifetimes were obtained by fitting to a single exponential decay in Kaleidagraph (Synergy Software). Pause strength was calculated as pause efficiency × pause lifetime, with efficiency taken as 1, and normalized where indicated to the mean of the no-asRNA control measured in the same experiments. Pause lifetimes were compared with the no-asRNA control of the same scaffold, matched by experiment date, using repeated-measures one-way ANOVA with Dunnett’s multiple comparisons test (Figure 2-11), a mixed-effects analysis with Dunnett’s test where a replicate was missing (Figure 2-12), or a one-tailed paired t-test (Figure 2-14; two-tailed values are given in the legend). Data in different figures are from independent experiments.

### Intrinsic Transcript Cleavage

U17 ECs (200 nM) were reconstituted on *bglF* pause scaffold in HEPES elongation buffer (HB; 25 mM HEPES-KOH, pH 8.0, 50 mM KCl, 5 mM MgCl₂, 1 mM DTT, 25 µg acetylated BSA/mL, 5% glycerol) as described above for transcription pause assays. The RNA was radiolabeled by reaction with [α-³²P]CTP for 10 min at 30°C to form labeled C18 ECs. Labeled C18 ECs were immobilized on washed magnetic Streptavidin M-280 Dynabeads by incubation for 15 min at room temperature, then washed and resuspended in HB buffer. The immobilized C18 ECs were incubated with HB containing CTP and UTP (10 µM each) and antisense RNA oligo (#15182, 10 µM), scrambled antisense RNA oligo (#6579, 10 µM), or no oligonucleotide at 30 °C for 10 min to form C22 ECs. The beads were washed with wash buffer (WB; same as HB but without MgCl₂) containing the same oligonucleotide (10 µM) to remove cleaved RNA products and unincorporated CTP and UTP. The washed C22 ECs were resuspended in 50 µL cleavage buffer (CB; 25 mM Tris-HCl, pH 9.0, 50 mM KCl, 20 mM MgCl₂, 1 mM DTT, 25 µg acetylated BSA/mL, 5% glycerol) prewarmed to 30 °C and incubated at 30 °C to initiate hydrolysis. CB did not contain free oligonucleotide. Reaction samples were removed at 3, 6, 10, 20, 40, 60, 90, 120, and 150 min, quenched with 2X stop solution, and separated by electrophoresis through a denaturing 20% polyacrylamide (19:1 acrylamide:bisacrylamide), 8M urea gel in 0.5X TBE buffer.

The amount of starting C22 RNA and the cleavage products were quantified by phosphorimaging. The relative fraction of each RNA species at each time point was calculated as the intensity of that band divided by the summed intensity of the C22 RNA and the −4 and −5 cleavage products, without background subtraction. The time-zero point, before cleavage was initiated, was set to 100% C22 RNA. Data are from two independent experiments.

## REFERENCES

1. Zhang J & Landick R A two-way street: Regulatory interplay between RNA polymerase and nascent RNA structure. Trends Biochem Sci 41, 293–310 (2016).

2. Landick R Transcriptional pausing as a mediator of bacterial gene regulation. Annu Rev Microbiol 75, 291-314 (2021).

3. Kang JY, et al. RNA Polymerase Accommodates a Pause RNA Hairpin by Global Conformational Rearrangements that Prolong Pausing. Mol Cell 69, 802–815 e805 (2018).

4. Guo X, et al. Structural basis for NusA stabilized transcriptional pausing. Mol Cell 69, 816–827 e814 (2018).

5. Andrecka J, et al. Single-molecule tracking of mRNA exiting from RNA polymerase II. Proc Natl Acad Sci U S A 105, 135–140 (2008).

6. Hein PP, et al. RNA polymerase pausing and nascent-RNA structure formation are linked through clamp-domain movement. Nat Struct Mol Biol 21, 794–802 (2014).

7. You L, et al. Structural basis for intrinsic transcription termination. Nature 613, 783–789 (2023).

8. Bernecky C, Plitzko JM, & Cramer P Structure of a transcribing RNA polymerase II-DSIF complex reveals a multidentate DNA-RNA clamp. Nat Struct Mol Biol 24, 809–815 (2017).

9. Nudler E RNA polymerase backtracking in gene regulation and genome instability. Cell 149, 1438-1445 (2012).

10. Palangat M, Meier TI, Keene RG, & Landick R Transcriptional pausing at +62 of the HIV-1 nascent RNA modulates formation of the TAR RNA structure. Mol Cell 1, 1033–1042 (1998).

11. Carrocci TJ & Neugebauer KM Emerging and re-emerging themes in co-transcriptional pre-mRNA splicing. Mol Cell 84, 3656–3666 (2024).

12. Li X, et al. U1 snRNP and RNA polymerase II interaction is predominantly mediated by Prp40 rather than U1-70K in yeast. Nucleic Acids Res 54, (2026).

13. Zhang S, et al. Structure of a transcribing RNA polymerase II-U1 snRNP complex. Science 371, 305–309 (2021).

14. Mimoso CA & Adelman K U1 snRNP increases RNA Pol II elongation rate to enable synthesis of long genes. Mol Cell 83, 1264–1279 e1210 (2023).

15. Fong N, et al. Widespread exon definition is promoted by the U1 snRNP 70K subunit and requires sites of contact with RNA Polymerase II. bioRxiv, (2026).

16. Friedman LJ & Gelles J Multi-wavelength single-molecule fluorescence analysis of transcription mechanisms. Methods 86, 27–36 (2015).

17. Harden TT, et al. Alternative transcription cycle for bacterial RNA polymerase. Nat Commun 11, 448 (2020).

18. Rosen GA, et al. Dynamics of RNA polymerase II and elongation factor Spt4/5 recruitment during activator-dependent transcription. Proc Natl Acad Sci U S A 117, 32348–32357 (2020).

19. Larson JD, Rodgers ML, & Hoskins AA Visualizing cellular machines with colocalization single molecule microscopy. Chem Soc Rev 43, 1189–1200 (2014).

20. Larson J, et al. Design and construction of a multiwavelength, micromirror total internal reflectance fluorescence microscope. Nat Protoc 9, 2317–2328 (2014).

21. Roca X, Krainer AR, & Eperon IC Pick one, but be quick: 5’ splice sites and the problems of too many choices. Genes Dev 27, 129–144 (2013).

22. Mount SM A catalogue of splice junction sequences. Nucleic Acids Res 10, 459-472 (1982).

23. Kondo Y, Oubridge C, van Roon AM, & Nagai K Crystal structure of human U1 snRNP, a small nuclear ribonucleoprotein particle, reveals the mechanism of 5’ splice site recognition. Elife 4, (2015).

24. Kotovic KM, Lockshon D, Boric L, & Neugebauer KM Cotranscriptional recruitment of the U1 snRNP to intron-containing genes in yeast. Mol Cell Biol 23, 5768–5779 (2003).

25. Tardiff DF & Rosbash M Arrested yeast splicing complexes indicate stepwise snRNP recruitment during in vivo spliceosome assembly. RNA 12, 968–979 (2006).

26. Hansen SR, et al. Multi-step recognition of potential 5’ splice sites by the Saccharomyces cerevisiae U1 snRNP. Elife 11, (2022).

27. Davis DR Stabilization of RNA stacking by pseudouridine. Nucleic Acids Res 23, 5020-5026 (1995).

28. Kierzek E, et al. The contribution of pseudouridine to stabilities and structure of RNAs. Nucleic Acids Res 42, 3492–3501 (2014).

29. Newby MI & Greenbaum NL Investigation of Overhauser effects between pseudouridine and water protons in RNA helices. Proc Natl Acad Sci U S A 99, 12697–12702 (2002).

30. Kolb KE, Hein PP, & Landick R Antisense oligonucleotide-stimulated transcriptional pausing reveals RNA exit channel specificity of RNA polymerase and mechanistic contributions of NusA and RfaH. J Biol Chem 289, 1151–1163 (2014).

31. Fedoroff O, Salazar M, & Reid BR Structure of a DNA:RNA hybrid duplex. Why RNase H does not cleave pure RNA. J Mol Biol 233, 509–523 (1993).

32. Kang JY, Mishanina TV, Landick R, & Darst SA Mechanisms of transcriptional pausing in bacteria. J Mol Biol 431, 4007–4029 (2019).

33. Palangat M & Landick R Roles of RNA:DNA hybrid stability, RNA structure, and active site conformation in pausing by human RNA polymerase II. J Mol Biol 311, 265–282 (2001).

34. Zamft B, Bintu L, Ishibashi T, & Bustamante C Nascent RNA structure modulates the transcriptional dynamics of RNA polymerases. Proc Natl Acad Sci U S A 109, 8948–8953 (2012).

35. Palo MZ, Zhu J, Mishanina TV, & Landick R Conserved trigger loop histidine of RNA polymerase II functions as a positional catalyst primarily through steric effects. Biochemistry 60, 3323–3336 (2021).

36. Scharfen L, Vock IW, Simon MD, & Neugebauer KM Rapid folding of nascent RNA regulates eukaryotic RNA biogenesis. Mol Cell 85, 1561–1574 e1565 (2025).

37. Bao Y, Cao X, & Landick R RNA polymerase SI3 domain modulates global transcriptional pausing and pause-site fluctuations. Nucleic Acids Res 52, 4556–4574 (2024).

38. White DS, Dunyak BM, Vaillancourt FH, & Hoskins AA A sequential binding mechanism for 5’ splice site recognition and modulation for the human U1 snRNP. Nat Commun 15, 8776 (2024).

39. Li X, et al. CryoEM structure of Saccharomyces cerevisiae U1 snRNP offers insight into alternative splicing. Nat Commun 8, 1035 (2017).

40. Oesterreich FC, et al. Splicing of Nascent RNA Coincides with Intron Exit from RNA Polymerase II. Cell 165, 372–381 (2016).

41. Staley JP & Guthrie C An RNA switch at the 5’ splice site requires ATP and the DEAD box protein Prp28p. Mol Cell 3, 55–64 (1999).

42. Freund M, et al. Extended base pair complementarity between U1 snRNA and the 5’ splice site does not inhibit splicing in higher eukaryotes, but rather increases 5’ splice site recognition. Nucleic Acids Res 33, 5112–5119 (2005).

43. Wang K, Wernersson R, & Brunak S The strength of intron donor splice sites in human genes displays a bell-shaped pattern. Bioinformatics 27, 3079–3084 (2011).

44. Hoskins AA, et al. Ordered and dynamic assembly of single spliceosomes. Science 331, 1289–1295 (2011).

45. Baek I, et al. A set of Saccharomyces cerevisiae integration vectors for fluorescent dye labeling of proteins. G3 (Bethesda) 12, (2022).

46. Kaplan CD, Larsson KM, & Kornberg RD The RNA polymerase II trigger loop functions in substrate selection and is directly targeted by alpha-amanitin. Mol Cell 30, 547–556 (2008).

47. Bronson JE, Fei J, Hofman JM, Gonzalez RL, Jr., & Wiggins CH Learning rates and states from biophysical time series: a Bayesian approach to model selection and single-molecule FRET data. Biophys J 97, 3196–3205 (2009).

