## Supplemental Figures for "RNA Polymerase II and Bacterial RNA Polymerase Respond Differently to RNA Duplex Formation Within the RNA Exit Channel"

Aaron A. Hoskins, [ahoskins@wisc.edu](mailto:ahoskins@wisc.edu)

Robert Landick, [rlandick@wisc.edu](mailto:rlandick@wisc.edu)

**This PDF file includes:**

Supplemental Figures S1-S3

Supplemental Tables S1-S5

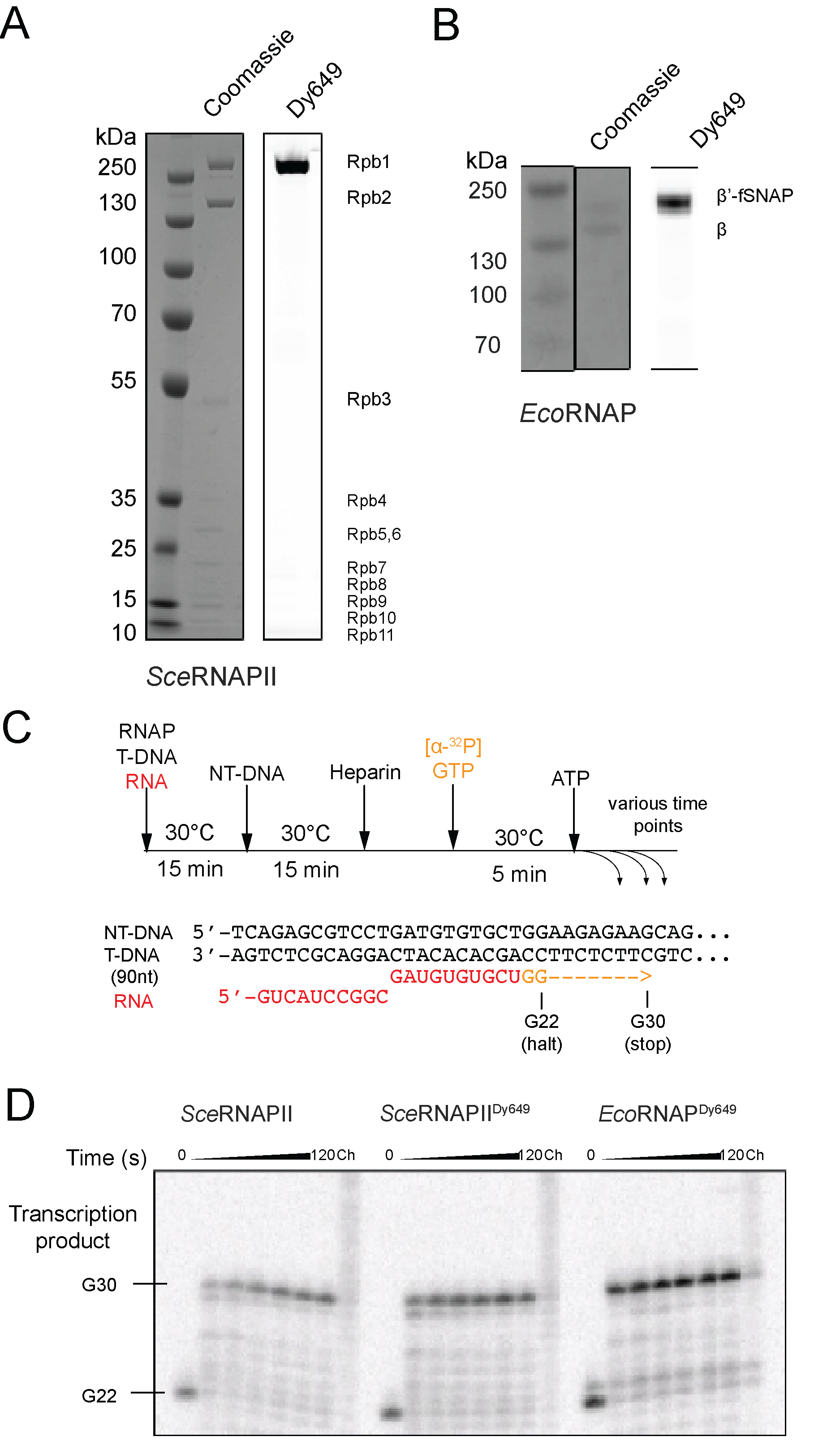

**Supplemental Figure S1. Purification and Activity of Labeled RNAPs.** (**A**) Coomassie-stain (left) and fluorescence (right) images of a SDS-PAGE gel of the purified fSNAP-tag labeled *Sce*RNAPII. (**B**) Coomassie-stain (left) and fluorescence (right) images of a SDS-PAGE gel of the purified fSNAP-tag labeled *Eco*RNAP. (**C**) (Top) Experimental steps in the transcription assay. RNA was labeled by incorporation of [α-^32^P] GMP and extended to G30. (Bottom) Nucleic acid scaffold for the transcription activity. (**D**) Representative denaturing PAGE gels showing transcription activity of the fSNAP-labeled *Sce*RNAPII and *Eco*RNAP.

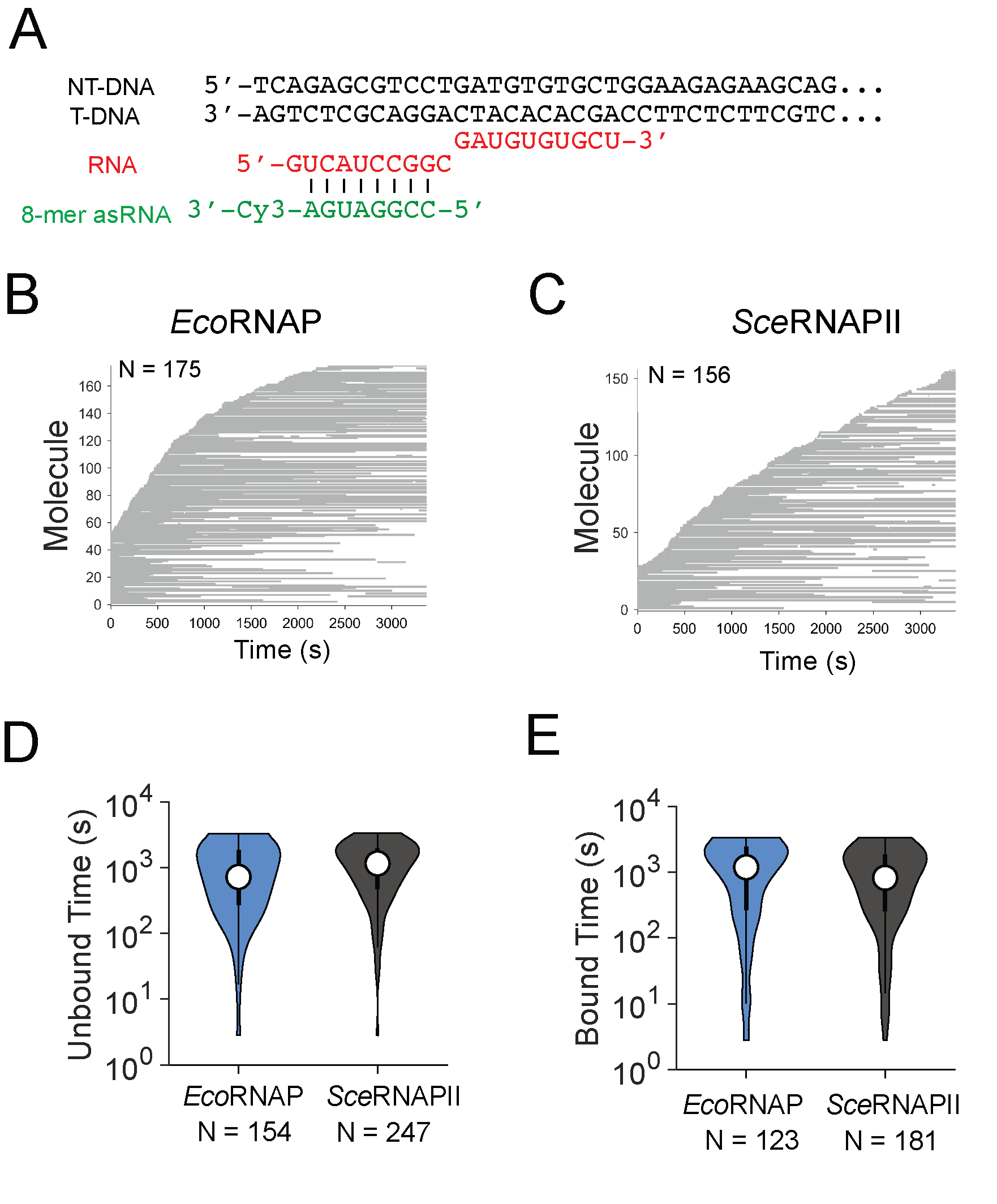

**Supplemental Figure S2. CoSMoS Binding Data for an 8-mer asRNA interacting with RNAPs.** (**A**) Nucleic-acid scaffold design for the CoSMoS assay with a 8-mer asRNA oligo. (**B**, **C**) Rastergrams illustrating the binding of the 8-mer asRNA to *Eco* (B) or *Sce* (C) ECs. The events were sorted based on the first asRNA arrival time. (**D**, **E**) Violin plots representing the dwell time distributions for unbound (D) and bound (E) events for the 8-mer asRNA to *Eco* or *Sce* ECs. Each violin plot is overlaid with a box plot that indicates the median (white circle) and interquartile range (thick lines).

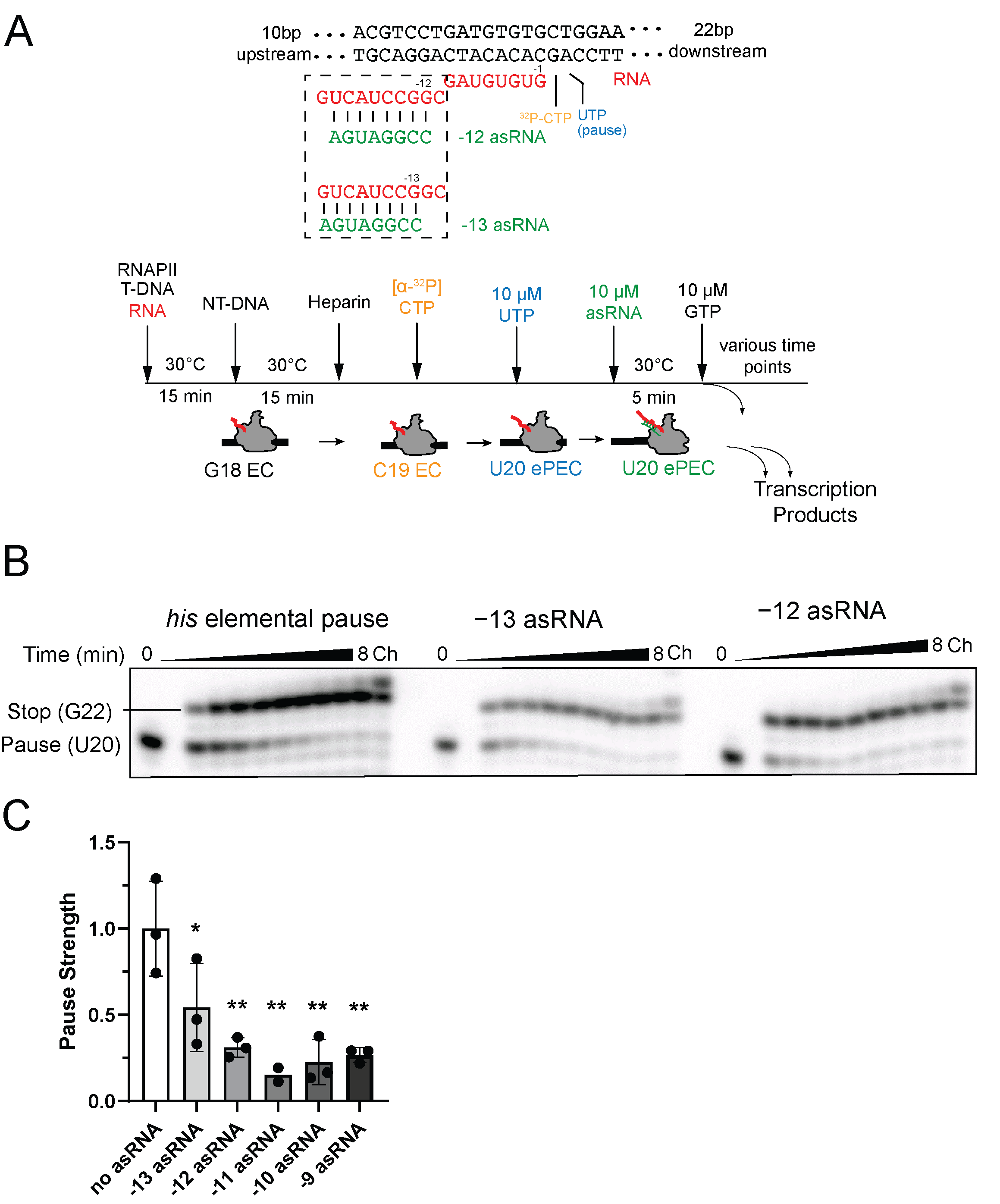

**Supplemental Figure S3.** **Nascent RNA duplex formation decreases pausing by *Sce*RNAPII on a *his* pause scaffold**. (**A**) (Top) Nucleic acid scaffold for the transcription pause assay based on the *his* pause signal. Experiments tested the positioning of the duplex from -9 to -13 relative to the active site or the impact of a scrambled asRNA control or asDNA. (Bottom) Experimental steps in the pausing assay. RNA was labeled by incorporation of [α-^32^P] CMP and extended to the pause position at U20, then allowed to transcribe until G22 by addition of GTP. (**B**) Representative gels of transcription pausing by *Sce* RNAPII with the -12 or -13 asRNAs. (**C**) Quantitation of relative pause strength from *Sce*RNAPII with different asRNAs or without asRNA at the *his* pause signal. Bars show the mean ± SD for three replicates except for the -11 asRNA in which only two replicates were used. *, *P* < 0.05; **, *P* < 0.01 versus the samples with no asRNA as determined by a repeated-measures one-way ANOVA matched by experiment date with Dunnett’s multiple-comparisons test.

**Supplemental Table S1. Unbound state lifetimes**

| **asRNA** | **EC** | **Fit** | **τ₁ (s) (Mean Lifetime)** | **N** | **Figure** |
| --- | --- | --- | --- | --- | --- |
| 8-mer | *Eco* | Single | 1115 ± 90 | 154 | S2D |
| 8-mer | *Sce* | Single | 1311 ± 83 | 247 | S2D |
| 7-mer | *Eco* | Single | 1114 ± 75 | 219 | 2F |
| 7-mer | *Sce* | Single | 1120 ± 73 | 233 | 2F |
| 8-mer | Eco | Single | 1100 ± 67 | 271 | 2C |
| -17 mismatch | *Eco* | Single | 1006 ± 60 | 276 | 2C |
| -15 mismatch | *Eco* | Single | 772 ± 25 | 942 | 2C |
| 8-mer | *Sce* | Single | 1244 ± 75 | 275 | 2E |
| -17 mismatch | *Sce* | Single | 1351 ± 83 | 268 | 2E |
| -15 mismatch | *Sce* | Single | 1050 ± 139 | 57 | 2E |

Mean lifetimes are identical to the fitted parameter τ_1_ for single exponential decay functions.

**Supplemental Table S2. Bound state lifetimes**

| **asRNA** | **EC** | **Fit** | **A₁** | **τ₁ (s)** | **τ₂ (s)** | **Mean bound time (s)** | **N** | **Colocalization %** | **Figure** |
| --- | --- | --- | --- | --- | --- | --- | --- | --- | --- |
| 8-mer | *Eco* | Single | — | 1375 ± 124 | — | 1375 ± 124 | 123 | 23% | S2E |
| 8-mer | *Sce* | Single | — | 1117 ± 83 | — | 1117 ± 83 | 181 | 25% | S2E |
| 7-mer | *Eco* | Single | — | 818 ± 66 | — | 818 ± 66 | 155 | 13% | 2G |
| 7-mer | *Sce* | Single | — | 695 ± 55 | — | 695 ± 55 | 158 | 20% | 2G |
| 8-mer | Eco | Single | — | 1353 ± 92 | — | 1353 ± 92 | 216 | 36% | 3B |
| -17  mismatch | *Eco* | Single | — | 856 ± 56 | — | 856 ± 56 | 234 | 41% | 3B |
| -15  mismatch | *Eco* | Double | 0.99 ± 0.01 | 51 ± 2 | 453 ± 210 | 55 ± 5 | 735 | 24% | 3B |
| 8-mer | *Sce* | Single | — | 889 ± 83 | — | 889 ± 83 | 207 | 25% | 3D |
| -17  mismatch | *Sce* | Double | 0.89 ± 0.04 | 30 ± 3 | 261 ± 84 | 55 ± 13 | 163 | 11% | 3D |
| -15  mismatch | *Sce* | — | — | — | — | n.d. | 39 | 2% | 3D |
| 7-mer  asRNA | *Eco* | Single | — | 818 ± 66 | — | 818 ± 66 | 155 | 13% | 4E |
| 7-mer  asDNA | *Eco* | Double | 0.93 ± 0.04 | 25 ± 3 | 223 ± 107 | 39 ± 11 | 123 | 7% | 4E |
| 7-mer  asRNA | *Sce* | Single | — | 695 ± 55 | — | 695 ± 55 | 158 | 20% | 4F |
| 7-mer  asDNA | *Sce* | Double | 0.88 ± 0.05 | 10 ± 2 | 222 ± 92 | 35 ± 15 | 72 | 8% | 4F |
| 7-mer  asRNA | Scaffold | Single | — | 551 ± 51 | — | 551 ± 51 | 117 | 12% | 4G |
| 7-mer  asDNA | Scaffold | Double | 0.63 ± 0.06 | 21 ± 4 | 292 ± 53 | 121 ± 26 | 126 | 10% | 4G |

Mean lifetimes are identical to the fitted parameter τ_1_ for single exponential decay functions. For double exponential functions the mean was calculated using the amplitudes as weighting factors for τ_1_and τ_2_.

**Supplemental Table S3. Bound state lifetimes for experiments with SS-containing nascent RNAs**

| **U1 mimic** | **Nascent RNA** | **Fit** | **A₁** | **τ₁ (s)** | **τ₂ (s)** | **Mean Lifetime** | **N** | **Colocalization %** | **Figure** |
| --- | --- | --- | --- | --- | --- | --- | --- | --- | --- |
| Unmodified | Fully complementary | Single | — | 831 ± 40 | — | 831 ± 40 | 429 | 37% | 4B |
| Unmodified | Yeast consensus | — | — | — | — | n.d. | 43 | 2% | 4B |
| Ψ-modified | Fully complementary | Single | — | 662 ± 50 | — | 662 ± 50 | 175 | 30% | 4C |
| Ψ-modified | Yeast consensus | — | — | — | — | n.d. | 44 | 2% | 4C |

Mean lifetimes are identical to the fitted parameter τ_1_ for single exponential decay functions.

**Supplemental Table S4.** Rate constants for intrinsic cleavage backtracked EC in the presence and absence of asRNA.

| **Condition** | **Fit** | **F_0_** | **k_obs_ (min⁻¹)** | **t½ (min)** | **P vs no asRNA** | **Figure** |
| --- | --- | --- | --- | --- | --- | --- |
| No asRNA (n = 3) | Single | 0.897 ± 0.018 | 0.0120 ± 0.0007 | 58 ± 3 | — | 6 |
| asRNA (n = 3) | Single | 0.885 ± 0.016 | 0.0038 ± 0.0003 | 183 ± 17 | < 0.0001 | 6 |
| Scrambled asRNA (n = 2) | Single | 0.913 ± 0.016 | 0.0111 ± 0.0006 | 62 ± 4 | 0.44 | 6 |

Data from all replicates of a condition were fit together to a single-exponential decay, F(t) = F_0_e⁻ᵏᵗ, with F_0_ unconstrained and the plateau fixed at zero. Values are ± SE of the fit. t½ was calculated as ln 2 / k_obs_, with its error propagated from the SE of k_obs_. n, number of independent replicates contributing to each fit. P, extra sum-of-squares F test against the no-asRNA control, comparing a shared rate constant with separate rate constants.

**Supplemental Table S5. Oligonucleotide sequences.**

| **Number** | **Oligonucleotide** | **Sequence (5′→3′)** |
| --- | --- | --- |
| **Single-molecule (CoSMoS) scaffold and antisense oligonucleotides** | | |
| 15649 | NT-DNA, 50 nt | TCAGAGCGTCCTGATGTGTGCTGGAAGAGAAGCAGAGGAAAACGGTTTTG |
| 15650 | T-DNA, 50 nt | /5Biosg/CAAAACCGTTTTCCTCTGCTTCTCTTCCAGCACACATCAGGACGCTCTGA |
| 13537 | RNA | rGrUrCrArUrCrCrGrGrCrGrArUrGrUrGrUrGrCrU |
| 15540 | RNA, non-complementary | rUrUrUrUrUrUrUrUrUrUrGrArUrGrUrGrUrGrCrU |
| 15784 | RNA, −17 U·U mismatch | rGrUrCrUrUrCrCrGrGrCrGrArUrGrUrGrUrGrCrU |
| 15785 | RNA, −15 G·G mismatch | rGrUrCrArUrGrCrGrGrCrGrArUrGrUrGrUrGrCrU |
| 16598 | RNA, *Sce* consensus 5′SS | rUrGrGrUrArUrGrUrUrArCrGrArUrGrUrGrUrGrCrU |
| 16599 | RNA, *Sce* 10 bp complementary 5′SS | rArGrGrUrArArGrUrArUrCrGrArUrGrUrGrUrGrCrU |
| 15539 | 8-mer asRNA, 3′-Cy3 | rCrCrGrGrArUrGrA/3Cy3Sp/ |
| 16236 | 7-mer asRNA, 3′-Cy3 | rCrCrGrGrArUrG/3Cy3Sp/ |
| 16579 | 7-mer asDNA, 3′-Cy3 | CCGGATG/3Cy3Sp/ |
| 16600 | *Sce* U1 snRNA mimic, 3′-Cy3 | rArUrArCrUrUrArCrCrU/3Cy3Sp/ |
| 16601 | *Sce* U1 snRNA mimic, Ψ5/Ψ6, 3′-Cy3 | rArUrArCrΨrΨrArCrCrU/3Cy3Sp/ |
| 15542 | DNA handle, scaffold-only control | /5Biosg/TCTCTTCTTGATCTCCTCTGATATCTTAAGGACGCTCTGA |
| 15541 | RNA, scaffold-only control, 3′-Cy5 | rGrUrCrArUrCrCrGrGrCrUrArArGrArUrArUrCrArGrArGrGrArGrArUrCrArArGrArArG/3Cy5Sp/ |
| **HIV-1 pause scaffold (bulk pause assay)** | | |
| 16395 | NT-DNA | GTACACTAGTATAGGGAACCCACTGCTTAAGCCTCAATAAAGCTTGCC |
| 16396 | T-DNA | GGCAAGCTTTATTGAGGCTTAAGCAGTGGGTTCCCTATACTAGTGTAC |
| 16430 | RNA | rUrGrGrUrArUrGrUrUrArUrArGrGrGrArArCrCrCrA |
| 16429 | asRNA, −15 | rArArCrArUrArCrCrArU |
| 16399 | asRNA, −14 | rUrArArCrArUrArCrCrA |
| 16470 | asDNA, −14 | TAACATACCA |
| 16448 | Scrambled asRNA, −14 | rArCrCrArCrArUrArArU |
| 16428 | asRNA, −13 | rArUrArArCrArUrArCrC |
| 16398 | asRNA, −12 | rUrArUrArArCrArUrArC |
| **HIV-1 pause scaffold with 5′ splice site, U1 duplex (bulk pause assay)** | | |
| 16445 | NT-DNA | GTACACATGCTTAGGGAACCCACTGCTTAAGCCTCAATAAAGCTTGCC |
| 16444 | T-DNA | GGCAAGCTTTATTGAGGCTTAAGCAGTGGGTTCCCTAAGCATGTGTAC |
| 16446 | RNA, *Hsa* 5′SS | rCrArGrGrUrArArGrUrUrArGrGrGrArArCrCrCrA |
| 16459 | RNA, *Sce* 5′SS | rUrGrGrUrArUrGrUrUrArGrGrGrArArCrCrCrA |
| 16447 | *Hsa* U1 snRNA mimic | rArUrArCrUrUrArCrCrUrG |
| 16460 | *Sce* U1 snRNA mimic | rArUrArCrUrUrArCrCrU |
| ***his* pause scaffold (bulk pause assay)** | | |
| 11614 | NT-DNA | GGTCAGTACGTCCTGATGTGTGCTGGAAGAGATTCAGAGTCTTCCAGTGG |
| 11613 | T-DNA | CCACTGGAAGACTCTGAATCTCTTCCAGCACACATCAGGACGTACTGACC |
| 12644 | RNA | rGrUrCrArUrCrCrGrGrCrGrArUrGrUrGrUrGrUrG |
| 12645 | asRNA, −13 | rCrGrGrArUrGrArC |
| 6598 | asRNA, −12 | rCrCrGrGrArUrGrA |
| 12747 | asRNA, −11 | rGrCrCrGrGrArUrG |
| 12748 | asRNA, −10 | rCrGrCrCrGrGrArU |
| 12749 | asRNA, −9 | rUrCrGrCrCrGrGrA |
| ***bgl* backtracking scaffold (intrinsic cleavage assay)** | | |
| 15183 | NT-DNA | /5Biosg/GGTCAGTACGTCCGTAGCTGGAACTCTTTCGGGTAAAGCCGCTGGATATCCCAGTGG |
| 15184 | T-DNA | CCACTGGGATATCCAGCGGCTTTACCCGAAAGAGTTCCAGCTACGGACGTACTGACC |
| 15181 | RNA | rArGrCrUrGrGrCrC |
| 15182 | asRNA | rUrUrUrGrGrCrCrArGrCrUrGrGrArArCrU |
| 6753 | Scrambled asRNA | rUrCrGrArGrArGrG |
